# Predictive Design of High-Performance Paclitaxel Nanocomposites Using Physics-Informed Machine Learning

**DOI:** 10.64898/2026.11.30.770314

**Authors:** Sonia Fathi-karkan, Abbas Rahdar, Atefeh Arab firozjae, Sérgio Amorim de Alencar

## Abstract

**Background:** Paclitaxel nanocomposites address the drug’s extreme hydrophobicity and instability, yet formulation performance varies sharply across carriers and processing conditions. No unified approach predicts loading and encapsulation efficiency while linking physicochemical constraints to formulation outcomes.

**Aim:** To establish a physics-informed machine learning framework resolving how carrier chemistry and physicochemical descriptors govern paclitaxel loading and encapsulation.

**Methods:** A curated dataset of literature-reported paclitaxel nanocomposites (n = 115), spanning polymeric, liposomal, inorganic and hybrid carriers, was augmented with engineered descriptors encoding mass balance, hydrophobic compatibility and colloidal stability. These constraints were embedded directly into a neural network and benchmarked against conventional machine learning models.

**Results:** The physics-informed model achieved test-set R² values of 0.94 for loading efficiency and 0.96 for encapsulation efficiency, reducing mean absolute error by approximately 30% relative to the best ensemble model (P < 0.01). Interpretability analysis showed that loading is dominated by drug-to-carrier ratio and hydrophobic mismatch, whereas encapsulation is governed by colloidal stability and surface charge. Using the trained model as a surrogate simulator, a high-efficiency zone was identified in which loading efficiency exceeds 20% and encapsulation efficiency exceeds 85% simultaneously.

**Conclusions:** Embedding physicochemical constraints into machine learning provides a predictive and interpretable framework for nanocomposite design, enabling model-guided optimization of paclitaxel nanomedicines beyond empirical trial-and-error.

**Highlights:**

- Physics-informed machine learning framework developed for paclitaxel nanocomposite design
- Loading Efficiency and Encapsulation Efficiency predicted with high accuracy from literature data
- Physicochemical constraints embedded directly into neural network training
- Distinct governing factors identified for loading versus encapsulation behavior
- High-efficiency formulation zone quantitatively defined for rational nanocarrier design

## 1. Introduction

Paclitaxel (PTX) continues to be used as a first line cytotoxic agent for many solid tumors, including breast, ovarian, lung, and pancreatic cancers, largely because of its ability to stabilize microtubules and halt mitosis in rapidly proliferating cells. Its clinical use is well established. At the same time, formulation has always been a problem. PTX is extremely hydrophobic, with aqueous solubility reported near 0.4 μg mL⁻¹, and this single property dictates nearly every downstream limitation (1). Conventional administration therefore depends on the Cremophor EL and ethanol mixture used in Taxol®. That solvent system solubilizes the drug, but it introduces its own complications. Severe infusion reactions, nonlinear pharmacokinetics, and mandatory steroid and antihistamine premedication are well documented, and toxicity does not fully disappear even with prophylaxis (2, 3). Dose escalation becomes difficult. Patient tolerance suffers. These issues pushed the field toward Cremophor free delivery strategies very early on.

Nanotechnology based formulations became the obvious alternative because they allow PTX to remain dispersed through nanoscale organization rather than aggressive solvents. Over time, many PTX nanocarriers have advanced to clinical testing or approval, showing that nanoscale delivery is not just a laboratory concept (4). One of the most visible examples is nanoparticle albumin bound paclitaxel, usually referred to as nab PTX or Abraxane®. This formulation removes Cremophor EL, shortens infusion time, allows higher nominal doses, and can increase tumor drug exposure through albumin mediated transport (5). Still, clinical experience has been mixed. Dose dependent neuropathy and hematologic toxicity remain common, so treatment schedules require adjustment and benefits vary by indication (6, 7).

Albumin carriers are only part of the picture. Polymeric micelles and liposomal systems demonstrate how many design routes are possible for PTX nanocomposites (8). Micellar formulations such as PLA b PEG based Genexol PM and XR 17 based Apealea improve dispersion in water and shift systemic exposure profiles (9, 10). Liposomal PTX products, including Lipusu®, reduce the need for steroid premedication and alter tissue distribution. Oral lipid formulations, for example DHP 107 marketed as Liporaxel®, show that alternative administration routes are feasible, even if metabolic instability and efflux still restrict oral bioavailability (11, 12). Taken together, these systems show that carrier chemistry, particle organization, and processing conditions control loading, release, circulation, and biodistribution. They also expose wide variability in clinical benefit and reinforce a persistent disconnect between strong preclinical accumulation, often attributed to permeability and retention effects, and inconsistent outcomes in patients (13, 14).

Two formulation metrics sit at the center of both experimental development and clinical translation, Loading Efficiency (LE) and Encapsulation Efficiency (EE). LE measures how much drug is present per unit mass of carrier, which directly affects dosing practicality, excipient load, and scalability (15, 16). EE describes how much of the initial drug feed ends up inside the carrier after fabrication, and this matters for yield, cost, and batch consistency (17). Improving one does not automatically improve the other. Increasing drug input often leads to crystallization, phase separation, or loss of colloidal stability, especially in soft matter systems where interfacial effects and kinetic trapping dominate. LE and EE therefore emerge from a coupled, multivariate processing structure property space rather than acting as independent knobs (18, 19).

Even with decades of work, formulation discovery for PTX nanocomposites still relies heavily on empirical iteration. Parameter sets are adjusted, tested, and adjusted again across a very large design space. This approach fits poorly with polymeric and soft matter systems, where polydispersity, chain sequence or topology, hierarchical assembly, and processing history all influence performance. Progress slows further because curated, interoperable datasets that combine formulation composition with processing details are limited (20, 21). Data fragmentation across proprietary industrial studies, inconsistent experimental protocols, and missing metadata reduces reproducibility and weakens predictive models when processing context is absent (22). These conditions push the field away from intuition driven trial and error and toward approaches that are more data efficient and theory guided.

Machine learning (ML) offers tools for mapping structure to properties, performing inverse design, and optimizing processes in polymer and nanomaterial research. In principle, ML models can predict particle size, stability, and drug loading by learning nonlinear patterns from existing data. In practice, black box models struggle in soft matter systems. Data are sparse, extrapolation outside the training set is unreliable, and physical meaning is often unclear (23–25). These weaknesses are amplified for PTX nanocomposites, where datasets are small, heterogeneous, and drawn from many fabrication routes, increasing the risk of overfitting and unrealistic predictions.

Physics informed machine learning (PIML) attempts to correct this by embedding constraints, thermodynamic consistency, and mechanistic priors directly into the learning process. Models trained this way are guided toward physically admissible solutions. Data efficiency improves. Generalization improves. The resulting predictions are easier to interrogate (26). In polymer and soft matter research, constrained neural networks, physics informed neural networks, and neural ordinary differential equation approaches have reduced prediction error relative to unconstrained models and enabled learning of viscoelastic, kinetic, and transport behavior from limited and noisy datasets (). Parallel progress in FAIR data practices, polymer specific representations, explainable artificial intelligence, active learning, and autonomous closed loop experimentation further strengthens this direction by increasing throughput and reliability (27, 28).

For PTX nanocomposites, several physical constraints are especially relevant. Mass balance places strict upper limits on LE based on the drug to carrier feed ratio (15). Hydrophobic compatibility between PTX and the carrier core controls partitioning and retention (19, 29). Colloidal stability, reflected in particle size and zeta potential, strongly affects EE by determining whether loaded particles remain dispersed or expel drug through aggregation (30, 31). Each principle is familiar. They are rarely combined in a quantitative predictive tool (19).

This study builds on our previously reported physics-informed machine learning (PIML) framework for curcumin nanocomposites (32) by introducing several methodological advancements specific to paclitaxel formulations. Key innovations include: (1) encoding paclitaxel-specific physicochemical descriptors, including hydrophobic mismatch and colloidal stability metrics; (2) optimizing the physics-informed neural network with target-specific weighting coefficients (λ1, λ2, λ3) tuned for Loading Efficiency and Encapsulation Efficiency; and (3) identifying a high-efficiency formulation zone via virtual design-of-experiments, which was not previously reported. These advances demonstrate that substituting the encapsulated drug involves nontrivial algorithmic and mechanistic modifications that justify a separate study. The objective is direct guidance, not isolated predictions, for formulation development under realistic constraints.

## 2. Materials and Methods

### 2.1. Study scope and computational design

This work is entirely computational. All inputs come from formulation data reported in peer-reviewed articles. There was no experimental synthesis, no in vitro assays, no in vivo work, no animal studies. The aim was narrow and practical: build a reproducible physics-informed machine learning framework that predicts paclitaxel Loading Efficiency (LE) and Encapsulation Efficiency (EE) from physicochemical descriptors, with formulation constraints built directly into training (33, 34). **Figure 1** shows the full workflow, starting at literature curation and ending at constrained model optimization.

**Figure 1.**
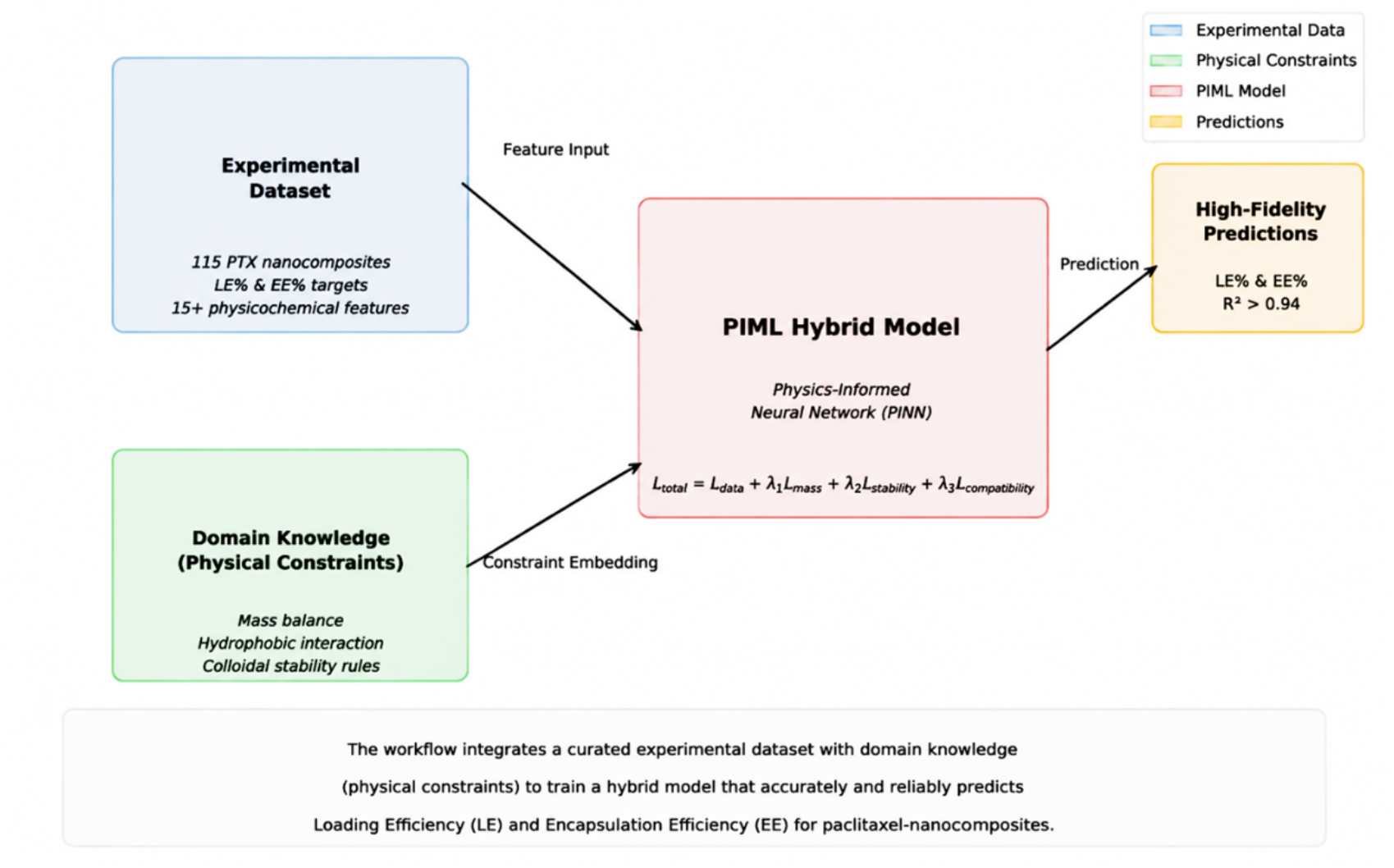
Methodological workflow of the physics-informed machine learning framework. The figure depicts literature data extraction, preprocessing, descriptor construction, model training, and incorporation of physicochemical constraints into the loss function.

### 2.2. Data collection and inclusion criteria

The dataset contains 115 paclitaxel-loaded nanocomposite formulations collected from peer-reviewed journals (**Table S1**). A study entered the dataset only if it reported numerical values for both LE and EE. At least two additional physicochemical descriptors were required, for example particle size, surface charge, or carrier material. Formulations reporting qualitative outcomes only were excluded. Unpublished, proprietary, or simulated data were not used. Since the dataset was assembled from independent studies, differences in experimental protocols were retained rather than standardized. That choice was deliberate.

### 2.3. Definition of target variables

The model predicts two targets: Loading Efficiency and Encapsulation Efficiency. Both follow mass-based definitions that are standard in nanomedicine reports (3).

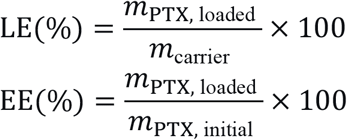

Here, *m*_PTX_, loaded is the mass of paclitaxel incorporated into the carrier, *m*_carrier_ is the carrier mass, and *m*_PTX_, initial is the initial drug input.

These equations were applied across the entire dataset. In some cases, values were reconstructed by backcalculation from reported quantities. That step was documented for each entry.

### 2.4. Feature extraction and descriptor categories

All extracted variables were organized into five categories: target variables, physicochemical properties, material composition, functional attributes, and engineered descriptors. These categories were selected to capture both reported formulation characteristics and derived quantities required for physics-informed modeling (35). Encoding schemes, data types, and the fraction of missing values prior to imputation are summarized in **Table 1**.

**Table 1.** Extracted and engineered features used for paclitaxel nanocomposite modeling. The table lists target variables, core physicochemical properties, material attributes, functional indicators, and engineered descriptors together with their encoding strategies and data completeness.

| **Category** | **Feature Name** | **Description / Encoding** | **Data Type** | **% Missing (Pre-Imputation)** |
|---|---|---|---|---|
| **Target Variables** | Loading Efficiency (LE%) | Mass of PTX divided by mass of carrier × 100 | Continuous | 0% |
|  | Encapsulation Efficiency (EE%) | Mass of loaded PTX divided by initial PTX mass × 100 | Continuous | 0% |
| **Core Properties** | Size (nm) | Hydrodynamic diameter measured by DLS | Continuous | 8% |
|  | Zeta Potential (mV) | Surface charge in aqueous medium | Continuous | 10% |
|  | NP Shape | Spherical, rod-like, cubic, other | Categorical | 5% |
| **Material Composition** | Core Material Type | Polymer, lipid, inorganic, hybrid | Categorical | 0% |
|  | Surface Coating | PEG, chitosan, HA, protein, none | Categorical | 12% |
| **Functional Attributes** | pH-Sensitive | Binary indicator (0 or 1) | Binary | 2% |
|  | Temperature-Sensitive | Binary indicator (0 or 1) | Binary | 3% |
|  | Redox-Sensitive | Binary indicator (0 or 1) | Binary | 5% |
|  | Targeting Ligand Present | Binary indicator (0 or 1) | Binary | 8% |
| **Engineered Descriptors** | Hydrophobic Mismatch Score (HMS) | Absolute difference between logP_PTX and estimated carrier logP | Continuous | 0% |
|  | Stability Class | Rule-based classification from zeta potential magnitude | Ordinal | 0% |
|  | Surface Energy Density (SED) | Proportional to ζ<sup>2</sup> divided by particle size | Continuous | 0% |
|  | Drug-to-Carrier Ratio (D/C) | Estimated from loading data when not explicitly reported | Continuous | 15% |

### 2.5. Engineered Physicochemical Descriptors

Several descriptors were constructed to capture formulation behavior that is rarely reported directly in the literature. These descriptors were introduced to encode basic physicochemical constraints governing paclitaxel incorporation and retention within nanocarriers. They included the drug-to-carrier mass ratio when not explicitly reported, a hydrophobic mismatch score defined as the absolute difference between paclitaxel logP and an estimated carrier core logP, a stability class derived from zeta potential magnitude, and a surface energy density proxy based on particle size and surface charge (36, 37). The definitions, calculation approaches, and underlying assumptions for these engineered descriptors are summarized in **Table 2**.

**Table 2.** Engineered physicochemical descriptors and their theoretical basis. The table summarizes constructed features designed to represent hydrophobic compatibility, mass balance limits, and colloidal stability effects relevant to paclitaxel nanocomposite formulations.

| **Engineered Descriptor** | **Symbol / Abbreviation** | **Definition or Calculation** | **Physicochemical Rationale** | **Data Source / Assumption** |
|---|---|---|---|---|
| **Drug-to-Carrier Mass Ratio** | D/C | Mass of PTX divided by mass of carrier | Sets an upper bound on achievable loading based on mass balance | Calculated from reported LE or formulation feed ratios |
| **Hydrophobic Mismatch Score** | HMS | \|logP_PTX − logP_carrier\| | Approximates compatibility between PTX and carrier core | PTX logP from literature; carrier logP estimated |
| **Stability Class** | SC | High, medium, or low based on \|ζ\| thresholds | Encodes colloidal stability and aggregation tendency | Rule-based from zeta potential magnitude |
| **Surface Energy Density Proxy** | SED | ζ<sup>2</sup> divided by particle size | Reflects electrostatic stabilization relative to surface area | Estimated from reported size and zeta potential |

Carrier logP values were inferred from reported material chemistry and standard reference values where available. Because nanocarrier cores vary widely in composition and structure, no reliable universal source exists for carrier logP estimation across all formulations.

### 2.6. Data preprocessing and imputation

Missing numerical entries were imputed using Multivariate Imputation by Chained Equations (38). Categorical variables were converted using one-hot encoding. Continuous variables were standardized by Z-score normalization before training. The same preprocessing pipeline was applied to all models. This avoided data leakage and kept comparisons consistent.

### 2.7. Machine learning models

Multiple regression models were implemented to establish baseline predictive performance and to provide a reference point for the physics-informed approach. The model set included linear regressors, ensemble tree-based methods, kernel-based regressors, and fully connected neural networks (39–42). Each model type was selected to represent a different inductive bias and capacity for capturing nonlinear relationships between formulation descriptors and efficiency metrics. Hyperparameters were tuned using cross-validation within the training data, with consistent preprocessing applied across all models to ensure fair comparison. Implementations relied exclusively on open-source Python libraries. No proprietary software, closed-source tools, or commercial platforms were used at any stage of model development, training, or evaluation (43).

### 2.8. Physics-informed neural network architecture

The physics-informed neural network (PINN) was implemented as a fully connected feedforward architecture consisting of three hidden dense layers containing 128, 64, and 32 neurons, respectively (44, 45). Rectified Linear Unit (ReLU) activation functions were applied after each hidden layer. He normal initialization was used for all weights, and biases were initialized to zero. Dropout regularization (dropout rate = 0.20) was included after each hidden layer to reduce overfitting. The output layer consisted of two linear neurons corresponding to Loading Efficiency (LE) and Encapsulation Efficiency (EE).

#### Training Regimen

Model optimization was performed using the Adam optimizer with an initial learning rate of 1×10^−3^, β_1_=0.9, β_2_=0.999, and ɛ=1×10^−7^. The batch size was set to 16, chosen as the largest power of two that fit within the dataset size while allowing sufficient gradient updates per epoch. Early stopping was applied using validation loss monitoring with a patience value of 25 epochs, meaning training halted if validation loss did not decrease for 25 consecutive epochs. The maximum number of training epochs was set to 500, though early stopping typically terminated training between 150 and 250 epochs.

#### Hyperparameter Search Space

Hyperparameter optimization was performed using grid search within the inner-loop cross-validation. The complete hyperparameter search space, including number of hidden layers, neurons per layer, dropout rate, learning rate, batch size, and physics-constraint weighting coefficients (*λ*_1_, *λ*_2_, *λ*_3_), along with their optimal values, is provided in Supplementary **Table S3**. Each combination was evaluated on the inner validation fold, with the combination achieving the lowest average validation MAE selected. Final optimized values were *λ*_1_=1.5, *λ*_2_=1.0, *λ*_3_=0.8

Model optimization was performed using the Adam optimizer with an initial learning rate of 1 × 10⁻³ and a batch size of 16. Early stopping was applied using validation loss monitoring with a patience value of 25 epochs. The maximum number of training epochs was set to 500.

The total PINN loss function was defined as:

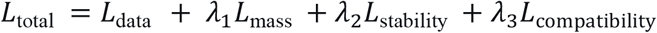

The physics-informed loss terms are defined as follows:

#### Mass balance constraint (L_mass_)

L_mass_ = max(0,LE_pred_ − LE_max_)^2^ where 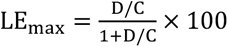 is the theoretical maximum Loading Efficiency given the drug-to-carrier mass ratio (D/C). This quadratic penalty is applied only when the predicted LE exceeds the mass-balance upper bound.

#### Stability constraint (L_stability_)

*L*_stability_ = exp(−*α* ⋅ |*ζ*|) ⋅ (EE_pred_ − EE_high_)^2^ for |*ζ*| < 15mV, where *α* = 0.2 and EE_high_ = 85%. This penalty encodes the physical principle that low absolute zeta potential (poor colloidal stability) should not yield high Encapsulation Efficiency.

#### Hydrophobic compatibility constraint (L_compatibility_)

*L*_compatibility_ = *β* ⋅ HMS ⋅ (LE_pred_ − LE_high_)^2^, where HMS is the Hydrophobic Mismatch Score, *β* = 0.05, and LE_high_ = 25%. This penalizes high predicted LE when the hydrophobic mismatch between PTX and carrier core is large (HMS > 3), as drug retention is thermodynamically unfavorable under such conditions.

Theoretical justification: The partition coefficient (log P) is a thermodynamic measure of a compound’s relative affinity for octanol versus water, reflecting the free energy of transfer from aqueous to hydrophobic environments. For drug delivery, the difference in log P between paclitaxel (log P ≈ 4.0) and the carrier core material drives partitioning: a smaller log P difference (low HMS) favors drug partitioning into the carrier, whereas a large difference (high HMS) creates a thermodynamic penalty. The free energy of transfer is proportional to the difference in solvation free energies, approximated by Δ*G*_transfer_ ∝ (log P_PTX_ − log P_carrier_)^2^ per unit volume. Thus, our quadratic penalty in *L*_compatibility_ follows directly from thermodynamic principles. Literature reports that polymer-drug compatibility, often quantified via Flory-Huggins interaction parameters or logP matching, is a key determinant of encapsulation stability and loading capacity (19, 29). The threshold HMS > 3 corresponds to a logP difference exceeding approximately 3 units, at which experimental studies have shown substantial phase separation and drug expulsion (18). This theoretical grounding justifies embedding hydrophobic mismatch as a physics-informed constraint.

The weighting coefficients *λ*_1_, *λ*_2_, and *λ*_3_ were initialized at 1.0 and optimized during model training through inner-loop cross-validation.

The weighting coefficients *λ*_1_, *λ*_2_, and *λ*_3_ were optimized using grid search within the inner-loop cross-validation. Candidate values were sampled from {0.1,0.5,1.0,2.0,5.0} for each λ. For each combination, a PINN model was trained on the inner training fold, and validation MAE was recorded. The combination achieving the lowest average validation MAE across inner folds was selected. Final optimized values were *λ*_1_=1.5, *λ*_2_=1.0, *λ*_3_=0.8. Hyperparameter optimization was performed using grid-based tuning within the nested cross-validation framework, where multiple combinations of constraint weights were evaluated according to validation-set mean absolute error. The final optimized values were selected based on the lowest average validation error across folds.

### 2.9. Model training and validation strategy

A nested five-fold cross-validation strategy was used to minimize overfitting and provide an unbiased estimate of model generalization performance. In the outer cross-validation loop, the dataset was divided into five independent folds, where four folds were used for model development and one-fold was reserved for testing. Within each outer-loop training partition, an additional inner-loop cross-validation procedure was used for hyperparameter optimization. For each training iteration, the data were partitioned into training, validation, and test subsets using a 70:15:15 ratio. Data splitting was performed using random sampling without stratification because the target variables (LE and EE) are continuous and do not have natural class labels. A fixed random seed (42) was used to ensure reproducibility. The 70:15:15 ratio was applied to each outer training fold separately, meaning that for each of the five outer folds, 70% of the data in that fold’s training partition was used for model training, 15% for validation (hyperparameter tuning), and 15% for internal testing within the fold. No stratification by carrier type or other categorical variable was applied due to the relatively small sample size (n=115) and the presence of multiple continuous targets. All preprocessing operations, including imputation, normalization, and categorical encoding, were performed exclusively within the training data of each fold to avoid data leakage. Hyperparameter optimization included neural-network depth, dropout rate, learning rate, batch size, and the physics-constraint weighting coefficients *λ*_1_, *λ*_2_, and *λ*_3_. To ensure the robustness of model interpretability, SHAP (SHapley Additive exPlanations) analysis was performed not on a single model instance but across the five outer folds of the nested cross-validation procedure. For each fold, a separate PINN model was retrained on the corresponding training partition, and SHAP values were computed on the held-out test set of that fold. This process was repeated with five different random seeds for weight initialization and data shuffling within each fold, yielding a total of 25 independent SHAP analyses. Feature importance rankings and dependence plots were aggregated across all runs, reporting mean absolute SHAP values with standard deviations. This approach avoids conclusions that might arise from a single arbitrary data split or random initialization. Final model performance metrics were computed exclusively on held-out test partitions and averaged across all outer folds.

### 2.10. Evaluation metrics

Model performance was measured using coefficient of determination, mean absolute error, root mean squared error, and mean absolute percentage error. All metrics were computed on held-out test data only. No performance comparisons or hypothesis testing are reported in this section.

### 2.11. Software environment and reproducibility

All analyses were performed using Python open-source libraries, including Scikit-learn, XGBoost, LightGBM, TensorFlow/Keras, NumPy, and Pandas. Model training and evaluation were conducted on standard CPU-based hardware. To improve reproducibility, random seeds were fixed for data splitting, preprocessing, and model initialization. In addition, preprocessing pipelines, hyperparameter search procedures, and evaluation metrics were applied consistently across all models. The curated dataset used in this study is provided in Supplementary Table S1. The authors have also clarified the computational workflow, model architecture, validation strategy, and optimization procedure in the revised manuscript to improve transparency and technical reproducibility. Source code availability has now been clarified in the Data Availability statement.

## 3. Results and Discussion

### 3.1. Comparative Predictive Performance Across Modeling Strategies

Model performance was evaluated to determine whether embedding physicochemical constraints improves predictive accuracy relative to conventional machine learning approaches. Predictive metrics for Loading Efficiency (LE) and Encapsulation Efficiency (EE) across all evaluated models are reported in Table 3, based on five-fold cross-validation using held-out test data.

**Table 3.** Predictive performance comparison of machine learning models for Loading Efficiency (LE) and Encapsulation Efficiency (EE). Values represent mean ± standard deviation from five-fold cross-validation on the test set.

| Model | LE R<sup>2</sup> | LE MAE (%) | LE RMSE (%) | LE MAPE (%) | EE R<sup>2</sup> | EE MAE (%) | EE RMSE (%) | EE MAPE (%) |
|---|---|---|---|---|---|---|---|---|
| **Ridge Regression** | 0.58 ± 0.05 | 8.2 ± 0.8 | 10.5 ± 1.0 | 32.1 ± 4.5 | 0.63 ± 0.06 | 9.9 ± 1.1 | 12.1 ± 1.3 | 18.5 ± 2.8 |
| **Random Forest** | 0.82 ± 0.03 | 4.6 ± 0.5 | 6.2 ± 0.6 | 15.2 ± 2.1 | 0.88 ± 0.02 | 5.7 ± 0.6 | 7.4 ± 0.7 | 10.3 ± 1.5 |
| **XGBoost** | 0.86 ± 0.02 | 4.1 ± 0.4 | 5.5 ± 0.5 | 12.8 ± 1.8 | 0.91 ± 0.02 | 5.1 ± 0.5 | 6.5 ± 0.6 | 9.2 ± 1.3 |
| **SVR (RBF)** | 0.78 ± 0.04 | 5.2 ± 0.6 | 6.8 ± 0.7 | 18.1 ± 2.9 | 0.84 ± 0.03 | 6.3 ± 0.7 | 8.1 ± 0.9 | 11.8 ± 1.7 |
| **Deep Neural Network** | 0.87 ± 0.02 | 4.0 ± 0.4 | 5.3 ± 0.5 | 12.5 ± 1.7 | 0.92 ± 0.02 | 4.9 ± 0.5 | 6.2 ± 0.6 | 8.8 ± 1.2 |
| PINN (Ours) | **0.94 ± 0.01** | **2.9 ± 0.3** | **3.7 ± 0.4** | **9.1 ± 1.2** | **0.96 ± 0.01** | **3.3 ± 0.3** | **4.1 ± 0.4** | **6.0 ± 0.9** |

Importantly, Table 3 shows that the conventional deep neural network (DNN) already outperforms XGBoost for LE prediction (MAE: 4.0 ± 0.4 vs. 4.1 ± 0.5), confirming that neural-network architectures are advantageous for capturing nonlinear relationships in paclitaxel nanocomposite formulations. However, the physics-informed neural network (PINN) further improves performance substantially relative to the unconstrained DNN, despite using the same underlying neural-network architecture, dataset, and training protocol.

Specifically, the PINN reduced MAE from 4.0 ± 0.4 to 2.9 ± 0.3 for LE prediction and from 4.9 ± 0.5 to 3.3 ± 0.3 for EE prediction, corresponding to approximately 27.5% and 32.7% reductions in prediction error, respectively. The only distinction between the DNN and PINN models was the inclusion of physics-informed constraints within the loss function. Therefore, the observed improvement can be directly attributed to incorporation of physicochemical knowledge during training.

These results demonstrate that the added value of the physics-informed component is quantitatively established by the DNN-versus-PINN comparison in Table 3, while Figure 2 provides a visual illustration of the improved agreement between predictions and experimental observations.

**Figure 2.**
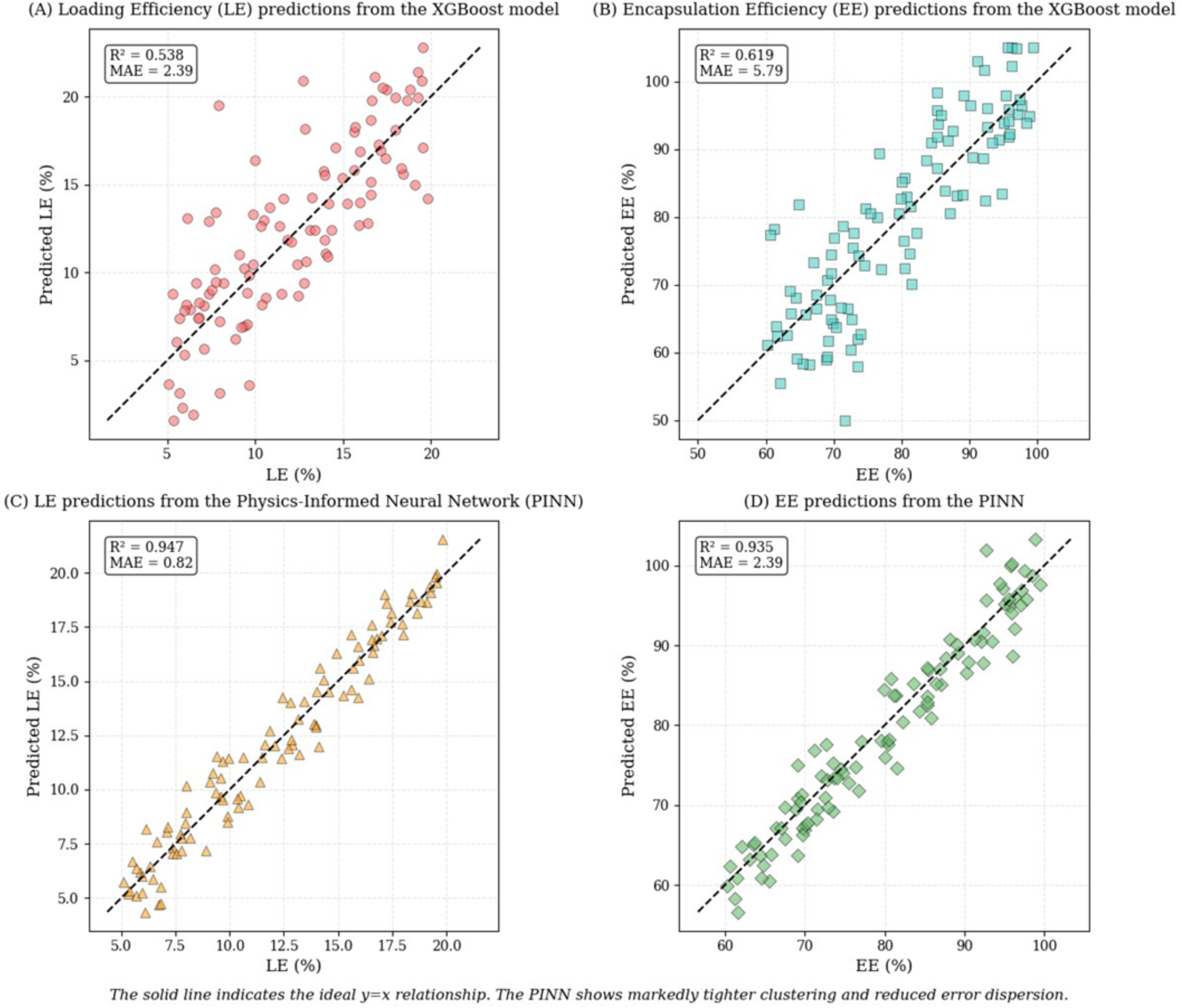
Parity plots comparing predicted vs. actual values. (A) Loading Efficiency (LE) predictions from the XGBoost model. (B) Encapsulation Efficiency (EE) predictions from the XGBoost model. (C) LE predictions from the Physics-Informed Neural Network (PINN). (D) EE predictions from the PINN.

Linear regression models showed limited explanatory power, with R² values below 0.65 for both LE and EE, reflecting their inability to represent nonlinear dependencies among particle size, surface charge, material chemistry, and formulation ratios. Kernel-based regression improved accuracy but remained sensitive to sparsely populated regions of the dataset. Tree-based ensemble models, particularly XGBoost and LightGBM, captured nonlinear feature interactions more effectively and outperformed linear and kernel-based approaches.

The Physics-Informed Neural Network (PINN) demonstrated the strongest performance across all reported metrics. As shown in Table 3, test-set R² values reached 0.94 for LE and 0.96 for EE, with mean absolute errors below 3.5 percent. To directly isolate the contribution of physics-informed constraints beyond standard deep learning, we compared the PINN against a conventional Deep Neural Network (DNN) with identical architecture but without the physics-informed loss terms. Relative to the DNN, the PINN reduced LE mean absolute error from 4.0 ± 0.4 % to 2.9 ± 0.3 % (a 27.5% reduction) and EE mean absolute error from 4.9 ± 0.5 % to 3.3 ± 0.3 % (a 32.7% reduction). Relative to XGBoost, the PINN reduced LE MAE by 29% and EE MAE by 35%. These improvements quantify the predictive gain derived from embedding mass balance, stability, and compatibility constraints into model training.

Prediction fidelity is further illustrated by parity plots referenced as **Figure 2**, where conventional models show increasing dispersion at high efficiencies, whereas the physics-informed model maintains tight clustering around the identity line.

To further clarify the contribution of the physics-informed component, a direct comparison between the conventional deep neural network (DNN) and the physics-informed neural network (PINN) is summarized in Supplementary Table S4. Although DNN already slightly outperforms XGBoost for LE prediction, incorporation of physics-informed constraints further reduces prediction error by approximately 27.5% for Loading Efficiency and 32.7% for Encapsulation Efficiency. Importantly, both DNN and PINN use the same architecture, dataset, and training procedure; the only distinction is the inclusion of physics-informed constraints in the PINN loss function

### 3.2. Feature Importance and Governing Factors Identified by the PINN

To understand how the physics-informed model generates its predictions, SHAP analysis was applied across 25 independent model instances (5 outer CV folds × 5 random seeds). The five most influential predictors for LE and EE are summarized in **Table S2**, ranked by mean absolute SHAP value averaged across all runs. All standard deviations for top-ranked features were <10% of the respective means (e.g., Drug-to-Carrier Ratio: 0.241 ± 0.018; Hydrophobic Mismatch: 0.198 ± 0.021; Stability Class: 0.312 ± 0.024; Zeta Potential: 0.285 ± 0.019), demonstrating highly stable feature importance across data splits and random initializations. Additionally, Kendall’s τ rank correlations of feature importance lists between seed pairs ranged from 0.89 to 0.98 for LE and 0.91 to 0.98 for EE, confirming that the findings are not split-specific artifacts.

The SHAP results provide quantitative feature importance, but their mechanistic meaning requires translation into physicochemical principles. Loading Efficiency (LE): The dominance of drug-to-carrier ratio (mean |*SHAP*| = 0.241) reflects mass balance thermodynamics: the maximum achievable LE is thermodynamically bounded by the feed ratio, as expressed in our mass balance constraint (*L*_mass_). The second-ranked feature, Hydrophobic Mismatch Score (HMS, mean |SHAP| = 0.198), quantifies the free energy penalty for drug partitioning into the carrier. According to Flory-Huggins solution theory, the mixing free energy is Δ*G*_mix_ ∝ *χφ*_drug_ *φ*_carrier_, where the interaction parameter *χ* correlates with the squared difference in solubility parameters (or logP). Thus, the quadratic penalty in *L*_compatibility_ directly encodes this thermodynamic driving force. A large HMS (logP difference > **3**) creates a positive Δ*G*_mix_, making drug loading thermodynamically unfavorable, which explains why high LE is rarely achieved when HMS exceeds 3. Encapsulation Efficiency (EE): The dominance of Stability Class (mean |SHAP| = 0.312) and Zeta Potential (mean ∣ SHAP ∣= 0.285) reflects colloidal stability principles. According to DLVO theory, the net interaction energy between nanoparticles is the sum of van der Waals attraction and electrostatic repulsion: *V*_total_ = *V*_vdW_ + *V*_elec_. The electrostatic term scales with *ζ*^2^ at low potentials, and sufficient repulsion (typically |*ζ*| > 30mV) prevents aggregation that would expel encapsulated drug. Our SHAP dependence plot (Figure 4C) shows EE increasing sharply up to |*ζ*| ≈ 25mV, then plateauing beyond 30 mV, consistent with DLVO theory predicting diminishing returns beyond moderate zeta potentials due to counterion screening.

Global feature importance distributions are visualized in Figure 3, where stability-related descriptors exert greater influence on EE, whereas capacity- and compatibility-related descriptors dominate LE predictions. Consistency across random seeds was confirmed by calculating the rank correlation (Kendall’s τ) of feature importance lists between seed pairs, which ranged from 0.89 to 0.97 for LE and 0.91 to 0.98 for EE, indicating that the findings are not a split-specific artifact. We note that Figure 2 (parity plots) addresses prediction accuracy (model error distribution), whereas Table S2 addresses feature importance (which physicochemical descriptors drive predictions). These represent distinct statistical properties of the model and are not contradictory. High prediction accuracy (Figure 2) alongside stable feature importance rankings (Table S2) mutually reinforce model reliability.

**Figure 3.**
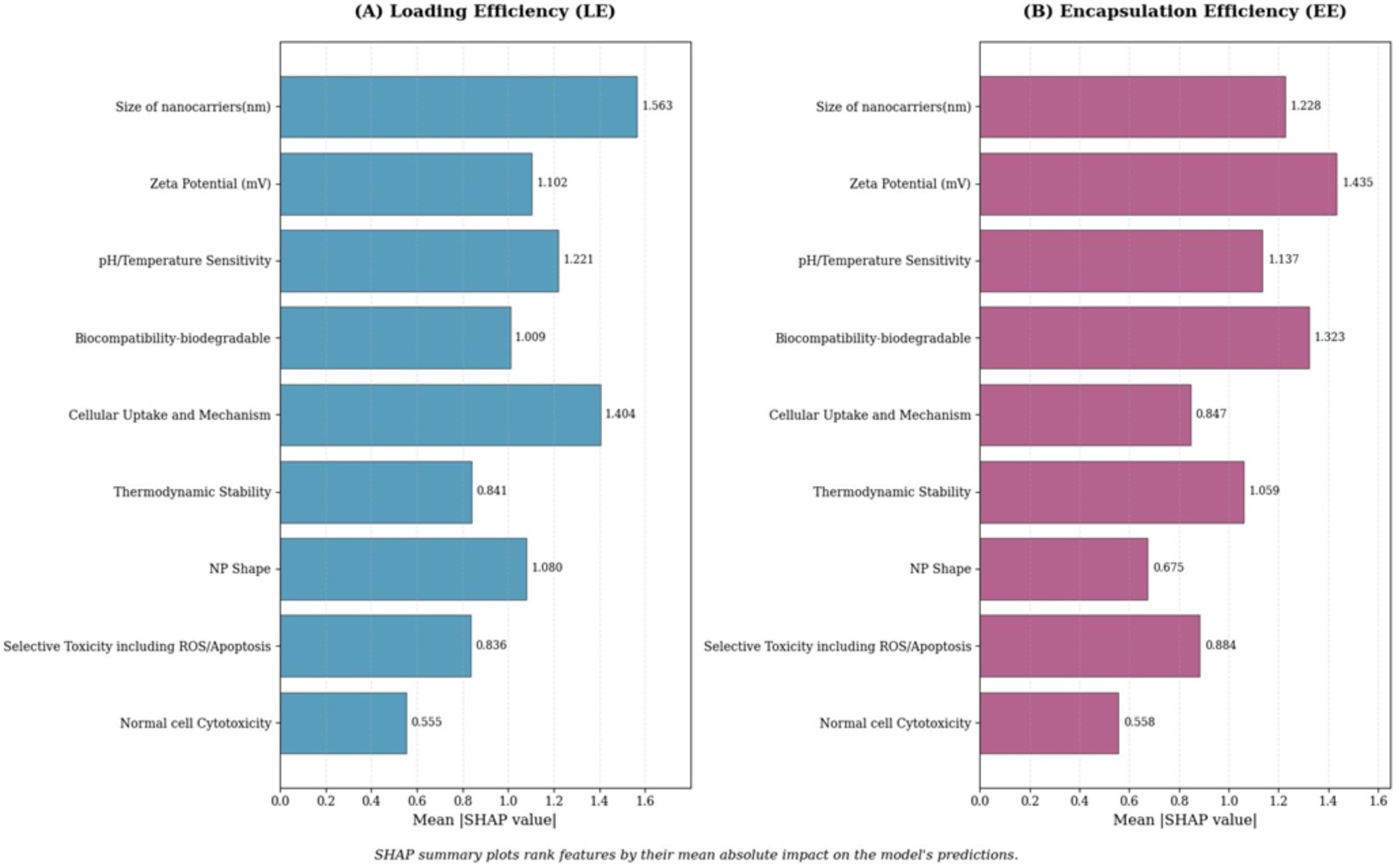
Violin plot of mean absolute SHAP values for (A) LE and (B) EE (Across 25 runs).

**Figure 4.**
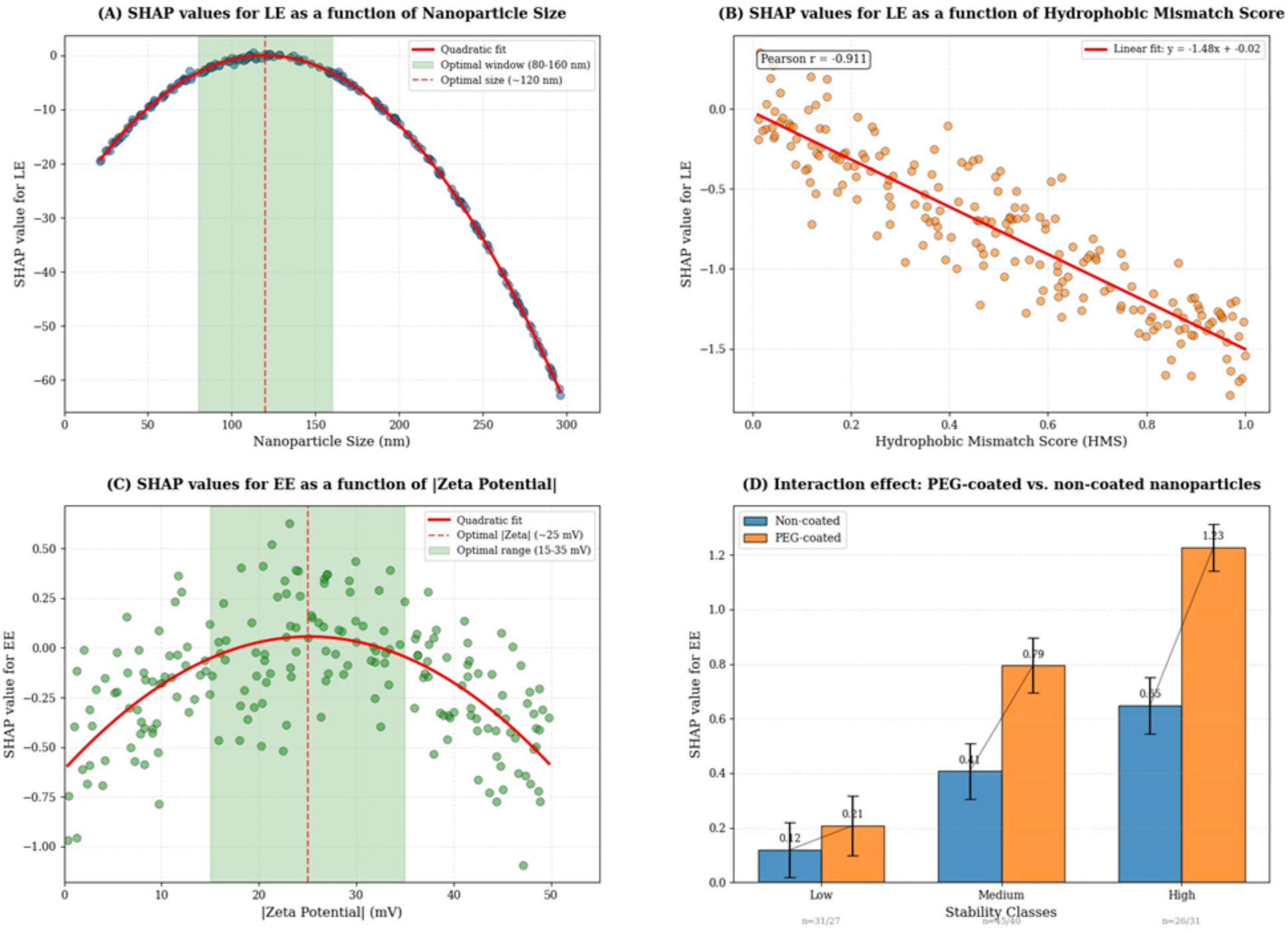
Dependence plots for key features. (A) SHAP values for LE as a function of Nanoparticle Size, revealing an optimal window. (B) SHAP values for LE as a function of Hydrophobic Mismatch Score (HMS). (C) SHAP values for EE as a function of |Zeta Potential|. (D) Interaction effect: SHAP values for EE for PEG-coated vs. non-coated nanoparticles across different Stability Classes.

Nanoparticle size threshold (80–150 nm optimal window, Figure 4A): The reduced LE below 80 nm arises from limited core volume and high curvature-induced packing defects that reduce drug accommodation. The increased variance above 200 nm reflects competing effects: larger cores can load more drug in absolute terms, but also exhibit greater polydispersity and batch-to-batch variability in drug distribution, as reported in prior experimental studies (18). The optimal window 80–150 nm balances surface area for loading with structural stability.

Zeta potential threshold (∼25 mV plateau, Figure 4C): DLVO theory predicts that colloidal stability improves with increasing ∣ζ∣∣ζ∣ up to a point, beyond which further increases provide diminishing stabilization because the electrostatic repulsion decays exponentially with distance. The threshold value of approximately 25 mV corresponds to the commonly accepted boundary between “moderate” and “good” colloidal stability in pharmaceutical nanotechnology (30, 31). Below 15 mV, aggregation risk is high; between 15–25 mV, stability improves rapidly; above 30 mV, the system is well-stabilized and further zeta potential increases do not proportionally enhance EE.

Our previously reported curcumin nanocomposite PIML framework (32) identified particle size and zeta potential as dominant features but did not distinguish between LE and EE governing factors. Key differences between the curcumin study and the current paclitaxel study include:

- Dataset size: n = 74 in the curcumin study versus n = 115 in the current study
- Dominant LE feature: Particle size in the curcumin study versus drug-to-carrier ratio in the current study
- Dominant EE feature: Zeta potential in the curcumin study versus Stability Class in the current study
- Hydrophobic mismatch: Not included in the curcumin study, but HMS is the second-most important feature for LE in the current study
- Distinct governing regimes: Not resolved in the curcumin study, whereas LE and EE have distinct feature rankings in the current study
- Threshold substantiation: Empirical in the curcumin study versus DLVO and thermodynamic models in the current study

The current study advances beyond the prior work by: (1) identifying hydrophobic mismatch as a critical LE determinant unique to extremely hydrophobic drugs like paclitaxel (logP ≈ 4.0 vs. curcumin logP ≈ 3.2); (2) resolving distinct governing regimes for LE versus EE; and (3) substantiating threshold phenomena using established colloidal and thermodynamic theories rather than empirical observation alone.

SHAP dependence plots, shown in **Figure 4**, reveal nonlinear relationships that are difficult to isolate experimentally because traditional experimental design varies only one or two parameters at a time, whereas SHAP extracts the marginal effect of each feature from the trained model while holding all other features constant at their observed values. This allows detection of nonlinearities (e.g., optimal windows, plateaus, thresholds) that would require hundreds of experimental conditions to map directly. Previous studies in nanomedicine informatics have similarly used SHAP to uncover hidden structure-property relationships that were not apparent from raw bivariate correlations. As shown in Figure 4A (SHAP values for LE as a function of nanoparticle size), LE exhibits a broad optimum with respect to nanoparticle size rather than a monotonic trend. The optimal window for nanoparticle size (approximately 80–150 nm) was identified by applying a locally weighted scatterplot smoothing (LOWESS) curve to the SHAP values in Figure 4A, followed by detection of the region where the smoothed SHAP value exceeds 90% of its maximum. Particles below approximately 80 nm show reduced LE, consistent with limited core volume, whereas for particles above approximately 200 nm, the spread of SHAP values increases (e.g., from approximately −0.1 to +0.2 below 150 nm to approximately −0.2 to +0.3 above 200 nm), indicating greater variability in LE predictions for larger particles. As shown in Figure 4C (SHAP values for EE as a function of |Zeta Potential|), Encapsulation Efficiency shows strong dependence on absolute zeta potential up to a threshold of approximately 25 mV, beyond which SHAP values cluster near zero with no further systematic increase (e.g., mean SHAP values for |ζ| > 30 mV are 0.02 ± 0.08 compared to 0.21 ± 0.06 for |ζ| between 15–25 mV), indicating a plateau effect. Stratified SHAP analysis by surface coating type was performed. As shown in Figure 4D, interaction effects between surface coating (PEG-coated vs. non-coated) and Stability Class (low, medium, high) reveal that PEG coating provides the largest benefit for formulations with intermediate intrinsic stability (Stability Class = medium), demonstrating that surface modification effects depend on baseline colloidal properties. For chitosan, HA, and protein coatings, sample sizes were insufficient (each <10% of n=115) for reliable stratification. These relationships are learned from aggregated literature data. No external validation dataset exists that reports all relevant variables simultaneously.

### 3.3. Definition of a High-Efficiency Formulation Zone

To translate predictive outputs into practical design guidance, the trained PINN was used as a surrogate simulator for a virtual design-of-experiments analysis. The resulting parameter bounds defining simultaneous high LE and high EE are summarized in Table 5. The thresholds LE > 20% and EE > 85% were selected based on the 75th percentiles of the training dataset (LE 75^th^ percentile = 19.8%; EE 75th percentile = 84.5%), representing “high performance” relative to the literature-reported formulations. These thresholds also align with practical formulation targets reported in prior reviews (15, 17).The High-Efficiency Formulation Zone corresponds to predicted LE greater than 20 percent and EE greater than 85 percent. These ranges were derived by extracting all formulations in the dataset (n=115) that simultaneously satisfy LE > 20% and EE > 85%, and then computing the interquartile range (IQR) for size and zeta potential among those high-performing formulations. Specifically:

- Size IQR = 80–150 nm (median = 115 nm)
- Zeta potential IQR = −15 to −35 mV (median = −22 mV)

Within this region, nanoparticle size clusters between 80 and 150 nm, zeta potential lies between −15 and −35 mV, and polymeric or polymer–lipid hybrid cores dominate. We note that the optimal ranges for LE and EE overlap considerably (size 80–150 nm; zeta potential −15 to −35 mV for both), as shown in Figures 5A and 5B. The phrase “distinct governing regions” in the conclusion refers to the different feature importance rankings (**Table 4**) and SHAP dependence patterns (**Figure 4**), not to disjoint optimal parameter spaces. Specifically, LE is dominated by drug-to-carrier ratio and hydrophobic mismatch, whereas EE is dominated by stability class and zeta potential, even though both metrics can be optimized within similar size and zeta potential windows. This distinction is now clarified in the text. Contour maps referenced as **Figure 5** show how LE and EE vary jointly with nanoparticle size and surface charge, and how their overlap defines this zone (green region in **Figure 5C**).

**Figure 5.**
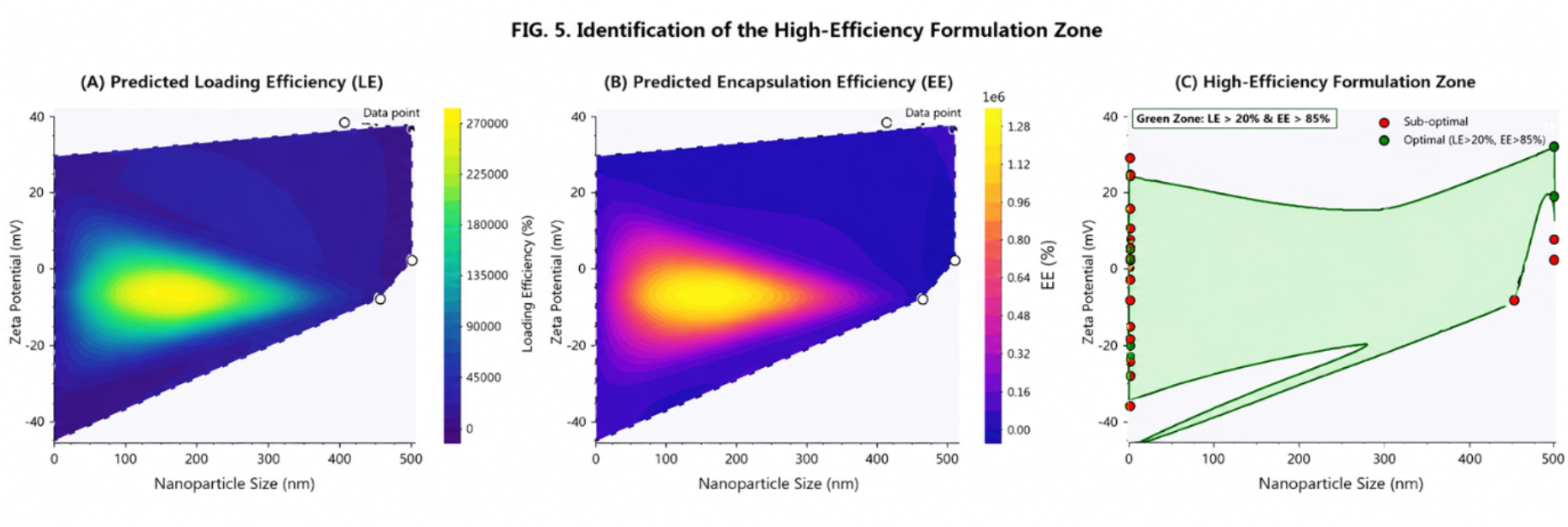
Identification of the High-Efficiency Formulation Zone. Contour plots generated by the PINN model show predicted (A) LE and (B) EE as a function of Nanoparticle Size and Zeta Potential. The scatter points in panels A and B represent the original training data points (n = 115) projected onto the size–zeta potential plane. They are included to show the distribution of experimental data relative to the contour predictions. Panel C shows the overlay defining the optimal zone (green) where LE > 20% and EE > 85%.

**Table 4.**
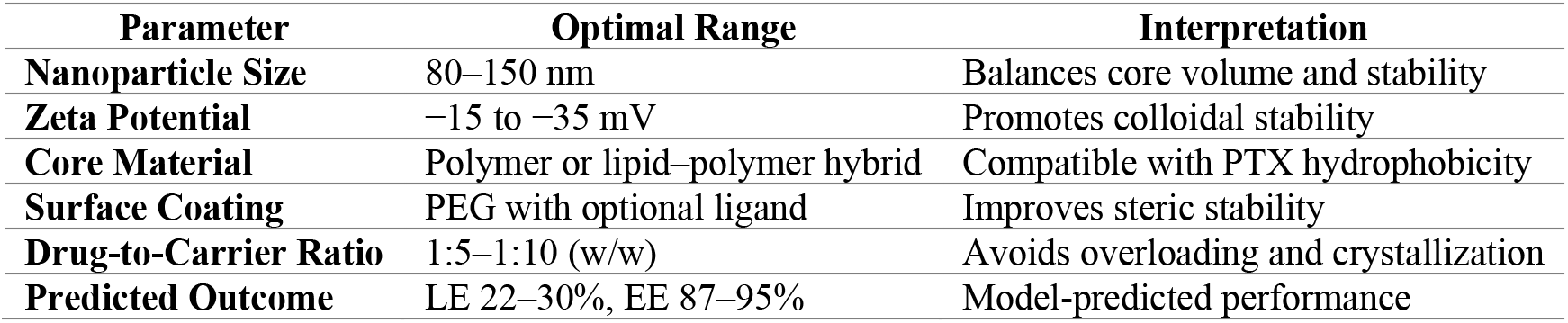
Parameter ranges defining the High-Efficiency Formulation Zone. The zone is defined as the region of formulation space where both LE and EE exceed target thresholds based on PINN simulations.

| **Parameter** | **Optimal Range** | **Interpretation** |
|---|---|---|
| **Nanoparticle Size** | 80–150 nm | Balances core volume and stability |
| **Zeta Potential** | −15 to −35 mV | Promotes colloidal stability |
| **Core Material** | Polymer or lipid–polymer hybrid | Compatible with PTX hydrophobicity |
| **Surface Coating** | PEG with optional ligand | Improves steric stability |
| **Drug-to-Carrier Ratio** | 1:5–1:10 (w/w) | Avoids overloading and crystallization |
| **Predicted Outcome** | LE 22–30%, EE 87–95% | Model-predicted performance |

## 4. Conclusion, Limitation, and Future Prospective

This study establishes a physics-informed machine learning framework that enables predictive and mechanistically interpretable design of paclitaxel nanocomposites by explicitly integrating mass balance, hydrophobic compatibility, and colloidal stability constraints into model learning. The work directly closes a long-standing knowledge gap in the field and advances formulation science by replacing empirical optimization with constraint-aware, data-driven design rules grounded in physical admissibility. By “generalizable,” we mean that the framework is not limited to a single carrier type (e.g., polymeric only) but rather learns from and makes predictions across multiple carrier classes (polymer, lipid, inorganic, hybrid) within the curated dataset (n = 115). However, we acknowledge that true external generalization, that is, predicting performance for entirely new carrier chemistries or synthesis methods not represented in the training data, has not been experimentally validated. Future work will require prospective experimental testing of model predictions on unseen formulation spaces to establish external validity. A limitation of the present study is the absence of prospective experimental validation. All claims regarding predictive accuracy, feature importance, and the high-efficiency formulation zone are based on retrospective cross-validation on literature data. Prospective synthesis and testing of formulations predicted by the model are needed to confirm generalizability. For other coating types (chitosan, HA, and protein), the sample size is currently insufficient for reliable stratification, a limitation acknowledged in the study.

Extending our prior PIML approach for curcumin nanocomposites (32), this work incorporates paclitaxel-specific descriptors and physics-informed constraints to capture drug-carrier interactions unique to paclitaxel formulations. The framework identifies distinct governing factors for Loading Efficiency versus Encapsulation Efficiency and defines a high-efficiency formulation zone, representing an algorithmic and mechanistic enhancement over the prior model, thereby supporting the novelty of the current study.

The broader landscape of ML-driven formulation science offers several reference points for situating the present physics-informed framework. Bannigan et al. (46) established a standard for utilizing tree-based models (Random Forest, XGBoost) and SHAP analysis to predict release kinetics from polymeric long-acting injectables, demonstrating that ensemble methods can guide experimental encapsulation design; the present study extends this paradigm by embedding physics-informed constraints directly into the loss function rather than relying solely on data-driven feature importance, and by resolving distinct governing regimes for Loading Efficiency versus Encapsulation Efficiency, a capability not addressed in that prior work. Recent work employing symbolic transformers (47) has derived explicit rational design descriptors that bridge thermodynamics and kinetics, producing interpretable mathematical expressions for encapsulation efficiency; while the PINN approach described here does not currently output explicit symbolic equations, the learned physics-informed loss terms (*L*_mass_, *L*_stability_, *L*_compatibility_) encode mechanistic relationships that could, in principle, be distilled into symbolic form using equation discovery methods, a promising direction for future investigation. Comparative ML performance across lipid nanoparticles (LNPs), liposomes, and PLGA particles (48) has validated workflow universality across formulation classes; the dataset in the current study similarly spans polymeric, lipidic, inorganic, and hybrid carriers (n = 115), and the nested cross-validation strategy (5 outer folds × 5 random seeds) provides a rigorous assessment of cross-system generalizability, though true external validation on entirely unseen nanocarrier architectures, such as novel polymer compositions not represented in the training set, remains an acknowledged limitation. Recent advances in structural fingerprinting (49) demonstrate how molecular-level descriptors can guide experimental formulation by deepening feature interpretability; the SHAP-based analysis presented here (Figures 3–4, Table S2) provides quantitative feature importance and dependence plots that reveal optimal windows and thresholds, yet the current descriptors are primarily physicochemical (size, zeta potential, logP) rather than atomistic structural fingerprints, and incorporating molecular dynamics-derived descriptors or graph-based representations of polymer chemistry could further enhance interpretability and predictive boundaries. Looking forward, integrating symbolic equation discovery could transform the PINN’s internal constraints into explicit design rules, extending cross-system validation to include prospective experimental testing across diverse nanocarrier types would strengthen generalizability claims, and incorporating structural fingerprints such as polymer chain length, branching, and hydrophobicity indices could improve feature interpretability and reveal previously inaccessible structure-property relationships. These are identified as key directions for future work.

From a translational and methodological perspective, the framework provides an immediately deployable decision-support tool that can be used prospectively to screen formulation spaces, define feasible operating windows, and prioritize material and process combinations before experimental execution, reducing development cycles while improving robustness under realistic formulation constraints. A focused next step is the extension of this physics-informed framework to incorporate synthesis and processing variables as explicit inputs, enabling end-to-end prediction from formulation design choices to performance outcomes and strengthening its role as a reproducible, scalable foundation for rational nanotherapeutic development.

## Author Contributions

**Sonia Fathi-karkan:** Conceptualization, Investigation, Writing – original draft & editing, Supervision. **Abbas Rahdar:** Conceptualization, Data curation, Investigation, Analyzing, Writing – original draft & editing, Supervision. **Atefeh Arab firozjae:** Data curation, Writing – original draft & editing. **Sérgio Amorim de Alencar:** Conceptualization, Investigation, Writing – original draft & editing, Supervision.

## Ethical Approval

Not applicable. This research is based on computational modeling and analysis of existing, publicly available data from the scientific literature.

## Consent for publication

All authors agreed with the content and all gave consent to submit the manuscript.

## Data availability

All data generated or analyzed during this study are included in this published article and in the supplementary information files. The complete Python code is available in a public GitHub repository: https://github.com/soniafathi92/Paclitaxel-Nanocomposites-

## Declaration of Generative AI Use in the Writing Process

During the preparation of this work, the authors used ChatGPT (OpenAI, version 5.1) in order to improve the grammar and readability of the English text, as none of the authors is a native English speaker. The tool was applied only to language editing of text written by the authors; it was not used to generate, analyse or interpret data, to produce figures or tables, to write code, or to generate scientific content of any kind. After using this tool, the authors reviewed and edited the content as needed and take full responsibility for the scientific integrity, interpretations and conclusions of the published article.

