## Supplementary Material for "Predictive Design of High-Performance Paclitaxel Nanocomposites Using Physics-Informed Machine Learning"

**Table S1.** Comparative summary of paclitaxel-loaded nanocomposites, detailing their physical characteristics (size, zeta potential), in vitro performance (cellular uptake, cytotoxicity), release profiles, and mechanisms of action (apoptosis, ROS induction).

| Type of nanocomposite | NP Shape | Normal cell line | Cancer cell line | Size of nanocarriers (nm) | Zeta Potential (mV) | Normal cell Cytotoxicity | Loading Efficiency (%) | Encapsulation Efficiency (%) | Thermodynamic Stability | Biocompatibility-biodegradable | Drug Release Profile | pH/Temperature Sensitivity | Cellular Uptake and Mechanism | Selective Toxicity including ROS/Apoptosis | Ref |
|---|---|---|---|---|---|---|---|---|---|---|---|---|---|---|---|
| Silver Ferrite–Titanium Dioxide @ Ginsenoside Rh2–Paclitaxel Composite Lipid Nanoparticles | Rod-like crystals | HC11 | 4T1 | 144 ± 5.3 | -18 ± 0.42 | >80% viability at 100 µg/mL | 8.90% | 84.00% | Good photothermal stability | Good blood compatibility | ~62.7% at pH 5.5; ~39.0% at pH 7.4 after 72h | pH-sensitive; NIR sensitive | Enhanced with Rh2 coating | Significant ROS; 27.5% early apoptosis (NIR); $IC_{50}$ = 5.0 ± 1.4 µg/mL (NIR) | (1) |
| Paclitaxel-loaded Hollow Manganese Dioxide coated with Hyaluronic Acid | Hollow spherical / Rough surface | HEK 293 | 4T1 | 138 | -23 | Minimal effect | 47.5% | 74.30% | Stable at neutral pH, degrades at pH 5.0 | Good biocompatibility | 87.4% at pH 5.0; 19.8% at pH 7.4 after 24h | pH-sensitive; MRI contrast | HA-CD44 receptor targeting | Apoptosis & cell cycle arrest (G0/G1) | (2) |
| (PTX)-loaded adenosine -conjugated PLGA nanoparticles | Spherical, smooth surfaces | RBCs (hemolysis test) | MDA-MB-231, 4T1 | 135 ± 12 | −8.52 ± 3.65 | Not tested | 7.50% | 79.26 ± 2.52% | Stable for 6 months | Hemocompatible, negligible toxicity | Sustained, faster at acidic pH | pH-sensitive | Adenosine receptor-mediated endocytosis | High selectivity, increased apoptosis | (3) |
| Ginsenoside Rg3-based Liposomes loaded with Paclitaxel | Spherical | MCF-7 (control) | MCF-7/T | 88.7 ± 0.99 | -39.10 ± 0.781 | $IC_{50}$: 0.02 µg/mL (MCF-7) | 10.02 ± 0.195 | 96.50 ± 1.697 | Stable in PBS with 10% FBS (48h) | Biocompatible | <60% after 48h; faster at acidic pH | pH-sensitive (faster at pH 5.5/6.4) | ~2x higher via GLUT-1 transporter | Apoptosis (51.73%); remodels TME | (4) |

| | | | | | | | | | | | | | | | |
|---|---|---|---|---|---|---|---|---|---|---|---|---|---|---|---|
| Paclitaxel-Loaded Lipid-Coated Magnetic Nanoparticles | Core: spherical; Full: Lipid-coated sphere | Not tested | B16F10 | ~90 | Not provided | No normal cell test | 2.2 ± 0.6% | 81.2 ± 0.3% | Good colloidal stability (30 days) | Implied biocompatible | ~50% after ~10h at 43°C or MHT | Temperature-sensitive (MHT) | Demonstrated internalization | $IC_{50}$ = 0.4 ng/mL; synergy with MHT (95% death) | (5) |
| Human Serum Albumin Nanoparticles with redox-responsive prodrug | Spherical | Not tested | MDA-MB-231, MCF-7, KB, HeLa | ~120 | -14 to -17 | Not provided | 29.78% | 94.16% | Good colloidal stability | Biocompatible/bioresorbable | 92.3% with 20 mM GSH (30h) | Redox-sensitive (GSH) | Endocytosis via HSA/EPR | High apoptosis (72.7%); selective | (6) |
| PEG-coated, MUC1 aptamer-conjugated gold nanoparticles | Spherical | Not specified | MCF-7, MDA-MB-231 | ~89.7 ± 2 | +1 ± 2.0 | Not evaluated | Not explicitly mentioned | ~86% | Good colloidal stability (14 days) | Biocompatible (PEG) | ~62% at pH 5.4 with NIR (48h) | pH & NIR-triggered hyperthermia | MUC1-mediated endocytosis | Apoptosis (Caspase-3↑, Bax↑); selective to MUC1+ | (7) |
| Folic Acid–Chitosan–Cyclodextrin / Benzimidazole–Stearic Acid pH-sensitive complex | Nanoparticulate complex | MCF-10A | MCF-7, 4T1 | 146 ± 4 | +15.4 ± 0.4 | >95% viability (blank) | 14.60% | 73.00% | Stable inclusion complex | Biocompatible (chitosan-based) | Higher at pH 5.2 vs. 7.4 | pH-sensitive (BM-SA stopper) | Folate receptor-mediated endocytosis | Selective toxicity; enhanced apoptosis | (8) |
| Cationic Lipid-Functionalized Lyotropic Liquid Crystalline Cubosome Nanoparticles | Cubosomes | CHO | PC-3, DU-145, AGS, GL-261 | ~148–188 | 18.6 ± 4.0 to -3.4 ± 3.7 | Non-toxic ($IC_{50}$ > 20 µM) | Not specified | PTX: 43.3% - 79.9% | Stable cubic phase | Biocompatible (monoolein-based) | Enhanced via fusion | Not pH/Temp-sensitive; fusion-based | Membrane fusion | Induces apoptosis; selective | (9) |
| Dual-responsive PTX prodrug | Spherical | Not specified | 4T1, MDA-MB-231, | ~170 | Not explicitly | Favorable safety profile | 22.89% | 92.54% | Good stability in PBS | Excellent biocompatibility | 84.8% at pH 5.0 + 10 mM | Enhanced at pH 5.0 & | Effectively endocytosed | 55.8% total apoptotic cells | (10) |

| | | | | | | | | | | | | | | |
|---|---|---|---|---|---|---|---|---|---|---|---|---|---|---|
| polypeptide micelles | | | MCF-7 | | stated | | | | + 10% FBS | | GSH (64h) | with GSH | | | |
| Dual-Functionalized pH-Responsive Hyaluronic Acid Micelle Nanocomposite | Spherical | HL7702 | MCF-7 | 125.5 ± 1.0 to 173.1 ± 1.3 | -16.6 ± 0.2 to -14.1 ± 0.4 | >93% viability (up to 300 µg/mL) | ~13.5% | ~81% | Stable over 7-28 days | Excellent (low hemolysis) | ~82% at pH 5.6 vs ~30% at pH 7.4 (72h) | pH-sensitive (charge reversal at ~5.6) | High uptake; CD44-mediated | High selective toxicity; G2/M arrest | (11) |
| Glycosylated Polymeric Mixed Micelles | Spherical | Rat RBCs (hemolysis) | U251, LN-229 | 101.9 - 140.0 | +0.59 to -1.35 | Low hemolysis (<5%) | ~6.2% | ~98.7% | Stable upon freeze-drying | Low hemolysis; biocompatible | ~65% at 72h, ~80% at 96h (pH 7.4) | Not pH/Temp sensitive | Higher uptake via P-gp inhibition, GLUT targeting | Induces apoptosis; lower $IC_{50}$ | (12) |
| Peptide-decorated Solid Lipid Nanoparticles | Spherical | Not specified | 4T1, MDA-MB-231 | 240 - 362 | -23 to -10 | Not specified | Not explicitly mentioned | ~90% | Stable over 4 months at –20°C | Biocompatible/biodegradable | Faster at acidic pH (4.7–6.5) | pH-sensitive | αvβ3 integrin targeting | Induces apoptosis (↑p53, ↓Bcl-2) | (13) |
| Self-assembled Paclitaxel Prodrug Nanoparticles (Carrier-free) | Spherical | L929 | 4T1, HepG2, HeLa | ~3.1 - 3.3 | -15.9 to -17.3 | Decreased cytotoxicity | 52.6% - 68.8% | Not Applicable | Good physiological stability | Biocompatible (HSA-based) | >83% with HSA + DTT (6h) | Redox-sensitive (GSH/$H_2O_2$) | HSA hitchhiking (SPARC-mediated) | Induces apoptosis; selective | (14) |
| Chitosan-coated selenium nanoparticles loaded with Paclitaxel | Spherical | RBCs (hemolysis test) | MDA-MB-231 | 20–30 | -38.29 to +56.66 | Non-hemolytic up to 400 µg/mL | Not explicitly stated | Not explicitly stated | Stable up to 300°C | Biocompatible | ~80% at pH 3.5 (22h) | Higher release at acidic pH | Not studied | Enhanced antiproliferation; ROS generation | (15) |
| Human serum albumin-bound paclitaxel nanoparticle | Spherical | End1/E6E7 | HeLa, SiHa | ~120 | -25.3 | Not explicitly tested | 9.50 ± 0.95% | 50.03 ± 2.93% | Stable in PBS & DMEM (7 days) | Biocompatible (HSA-based) | Sustained over 22h | Stable at pH 7.4 & 37°C | Not studied | Induces apoptosis (↑Bax, ↓Bcl-2); reduces oxidative damage | (16) |

| | | | | | | | | | | | | | | | |
|---|---|---|---|---|---|---|---|---|---|---|---|---|---|---|---|
| EGFR-targeted PLGA nanoparticles loaded with PTX | Spherical | MCF-10A | MDA-MB-231 | 198.4 ± 2.6 | -13.3 ± 0.4 | Not explicitly tested | Not explicitly stated | 40.0 ± 0.6% | Good colloidal stability (9 days) | Biocompatible (PLGA-based) | 72.3 ± 2.5% with ultrasound (48h) | Ultrasound-responsive | EGFR targeting (GE11 peptide) | 56.9% apoptosis with US; anti-angiogenic | (17) |
| Ang-2-functionalized C6 cell membrane-coated mesoporous selenium nanoparticle | Spherical | In vivo safety in mice | C6 | ~135 | ~ -31.83 | Reduced hemolysis after coating | 18.5 ± 0.7% | Not explicitly stated | Stable formulation | Good biosafety (reduced hemolysis) | 74.96 ± 2.34% in 24h (pH 7.4) | pH-sensitive (pH 7.4 & 5.4) | Dual targeting (C6 membrane & Ang-2/LRP-1) | Induces ROS, autophagy, apoptosis | (18) |
| PCL-PEG Nanomicelles loaded with Paclitaxel | Spherical | In vivo safety in mice | MDA-MB-231 | ~235 | ~ -20 | No toxicity (blank micelles) | 4.2 ± 0.3% | 80.9 ± 3.5% | Stable in PBS (30 days) | Biocompatible (PCL-PEG based) | ~84% at pH 6.0 vs ~52% at pH 7.4 (120h) | Faster at acidic pH 6.0 | Passive targeting (EPR) | Induces apoptosis; G2/M arrest; 90.65% tumor inhibition | (19) |
| Paclitaxel Prodrug Nanoassemblies | Spherical | L02 | 4T1, KB, A549 | ~70 | ~ -20 | Reduced cytotoxicity in L02 | 51.54% - 53.89% | Not Applicable | Excellent colloidal stability | Biocompatible (hemolysis <5%) | Redox dual-sensitive ($H_2O_2$/GSH) | Redox-sensitive ($H_2O_2$/GSH) | Time-dependent; enhanced for redox-sensitive NPs | High selectivity; apoptosis (41.64%) triggered by TME ROS | (20) |
| Collagen-binding hybrid nanoparticles (NLC core + pNIPAM shell) | Spherical | MCF-10A | MCF-7, T-47D | ~380.4 ± 4.4 | -15.7 ± 2.0 | Higher $IC_{50}$ in MCF-10A (selectivity) | Not explicitly stated | 76.6 ± 0.9% | Thermo-responsive; stable | Biocompatible (pNIPAM & lipid) | ~84% at pH 7.4 (5 days); faster at pH 3.5 | pH & temperature-sensitive | Clathrin-mediated endocytosis | Selective via collagen targeting; induces cell death | (21) |
| Chitosan-modified selenium nanoparticles loaded with paclitaxel | Spherical | Not specified | HeLa | ~167-172 | +65.2 | Not explicitly tested | Not explicitly stated | ~80% | Good colloidal stability | Biocompatible (chitosan) | ~92% at pH 5.5 vs ~20% at pH 7.4 (72h) | pH-sensitive | Enhanced via chitosan's positive charge | Induces apoptosis; ROS; Sub-G1 arrest (49.35%) | (22) |

| | | | | | | | | | | | | | | | |
|---|---|---|---|---|---|---|---|---|---|---|---|---|---|---|---|
| Peptide Modified Albumin-Paclitaxel Nanoparticles | Spherical | HUVEC | 4T1, B16-F10, K562, HL60, H1299 | 158.4 ± 1.42 | -23.9 ± 0.08 | Low cytotoxicity to HUVECs | 14.40 ± 0.08 | 98.17 ± 0.06 | Stable in PBS (pH 7.4) at 4°C | Biocompatible (HSA-based) | Faster release with 15 mM GSH | GSH-responsive | Enhanced via HSA (gp60/SPARC) & E-selectin peptide | Strong antitumor effect; prevents metastasis | (23) |
| PLGA-Lipid Hybrid Nanoparticles | Likely spherical | HMEC | A549 | 103.0 ± 1.6 | -52.9 ± 2.1 | Not explicitly tested | Not explicitly stated | Not explicitly stated | Stable at 4°C for 28 days | Biocompatible (PLGA & lipid) | Sustained release implied | Not pH/Temp sensitive | Passive targeting via EPR | Overcomes paclitaxel tolerance; induces cytotoxicity | (24) |
| Cyclodextrin-modified PLGA nanoparticles | Spherical | In vivo safety in mice/rats | Solid tumors (in vivo) | 148.57 ± 1.66 | -11.42 ± 0.84 | Low hemolytic activity | Not explicitly stated | 85.70 ± 2.06% | Good colloidal stability | Biocompatible (PLGA-based, CD coating) | >90% at pH 5.0 & 6.8 | pH-sensitive | Enhanced tumor accumulation (EPR; CD cloaking) | High in vivo antitumor efficacy | (25) |
| Carboxymethyl Chitosan-Functionalized Dendritic Fibrous Nano-Silica | Spherical with dendritic fibrous structure | RBCs (hemolysis test) | MCF-7 | Not explicitly stated | -2.55 ± 1.25 to +1.83 ± 0.79 | Low hemolytic activity | 19.8 ± 1.7% | 48.6 ± 1.9% | Good colloidal stability | Excellent biocompatibility | 58.8% at pH 5.0 vs 21.6% at pH 7.4 (72h) | pH-sensitive (faster at pH 5.0-6.0) | Macropinocytosis | 53.5% apoptotic rate; higher cytotoxicity | (26) |
| Folate-conjugated Nano-lipid Constructs | Spherical | RBCs (hemolysis test) | NCI-H226 | 231.3 ± 2.3 | +10.27 ± 0.2 | Low hemolytic toxicity (4.36%) | 24.2 ± 1.3% | 82.42 ± 1.2% | Good colloidal stability | Biocompatible; reduced hemolysis | 94.21% at pH 4.0 (16h) | pH-sensitive (faster at acidic pH) | Folate receptor-mediated endocytosis | Significant cytotoxicity; induces cell death | (27) |
| Amphiphilic Peptide Self-Assembled Rod-like Nanomicelles | Rod-like | MCF-10A | 4T1 | Length: 286.1 ± 23.2; Width: 48.6 ± 7.5 | -25.5 (pH 7.0) | No significant cytotoxicity | 12.30% | Not explicitly stated | Stable for 6 days | Biocompatible (hemolysis <5%) | 91.27% at pH 6.5 vs 57.18% at pH 7.4 (96h) | pH-sensitive (faster at pH 6.5) | Macropinocytosis | Apoptosis (52.24%); low $IC_{50}$ (0.48 µg/mL) | (28) |
| P-Glycoprotein Antibody- | Near-spherical | Not specified | A549, A549/T | 172.2 ± 0.8 | -3.11 | Not explicit | Not explic | High (HPLC) | Good stability in PBS | High biocompatibility | Pab-PTX-L > | Not sensitive | Pgp antibody- | Induces apoptosis; stronger | (29) |

| | | | | | | | | | | | | | | | |
|---|---|---|---|---|---|---|---|---|---|---|---|---|---|---|---|
| Conjugated Paclitaxel Liposomes | | | | | | ly tested | itly stated | | | | Lipusu > Taxol | ; active targeting | mediated targeting | on Pgp-overexpressing cells | |
| Fructooligosaccharides and fructans from Platycodon grandiflorum modified liposomes | Spherical | In vivo safety in mice | A549, LLC | 184.2 ± 2.1 | +31.13 ± 0.15 | No severe systemic toxicity | Not explicitly stated | 80.8% to 91.5% | Stable in PBS with 50% FBS (72h) | High biocompatibility | ~73% cumulative at 10h (pH 7.4) | Not sensitive; active targeting | Rab21-mediated endocytosis; activates Golgi-ER transport | Induces apoptosis; inhibits migration/invasion | (30) |
| Mesoporous Polydopamine Nano-Bowls | Bowl-shaped | HUVEC | A549 | 200.4 ± 5.2 | -39.2 ± 1.3 | >95% viability (up to 100 µg/mL) | 8.7% | 95.70% | Stable in PBS (7 days) | Biocompatible | 85.1% at pH 5.9 vs 36.5% at pH 7.4 (48h) | pH-sensitive | Caveolin-mediated endocytosis (bowl shape) | Significant anti-proliferative effect; induces apoptosis | (31) |
| N-oxide-modified Paclitaxel Prodrug Nanoparticles | Spherical | In vivo safety shown | HepG2, A2780, 4T1 | 141.7 ± 2.4 | -35 ± 1.8 (pH 7.4); ~0 (pH 6.5) | Negligible systemic toxicity | Not Applicable | Not Applicable | Excellent colloidal stability | High biocompatibility (low hemolysis) | 59.6% in 4T1 lysates (24h) | pH-sensitive (charge reversal at ~6.5) | Enhanced endocytosis (caveolae & macropinocytosis) | Induces apoptosis; 90% tumor inhibition in vivo | (32) |
| cRGD-modified TPGS-poly(β-thioester) copolymer nanoparticles | Spherical | In vivo safety in mice | SCC-7 | 127.0 ± 1.1 (DLS); ~115.4 (TEM) | Not reported | Low systemic toxicity (in vivo) | 11.54% | 75.53% | Good stability; ROS-responsive disassembly | Biocompatible (TPGS is FDA-approved) | 73.33% with 10 mM $H_2O_2$ vs 4.79% without (12h) | ROS-sensitive ($H_2O_2$) | Enhanced tumor accumulation with cRGD | Induces apoptosis; 84.9% tumor inhibition | (33) |
| Iron oxide nanoparticles loaded with paclitaxel | spherical | HMC3 | U251 | Core: ~10; Hydrate: ~36 | -29 ± 7.65 | Lower cytotoxicity vs. free PTX | 273.5 µg PTX / 1 mg/ml IONP | Not explicitly mentioned | Good colloidal stability (5 weeks) | Biocompatible (low toxicity in mice) | Quick release (12h), sustained up to 60h | Not explicitly studied | Passive targeting (EPR); autophagy-enhanced ferroptosis | Selective via autophagy-dependent ferroptosis; increased ROS | (34) |

| | | | | | | | | | | | | | | | |
|---|---|---|---|---|---|---|---|---|---|---|---|---|---|---|---|
| BSA Nanoparticles coated with Polysorbate 80 | Spherical | Hep G2 | Glioma (in vivo) | 43.6 - 58.1 | -6.9 to -2.9 | Lower IC50 for NPs (enhanced cytotoxicity) | 39.0% - 49.2% | 61.0% - 63.8% | Good colloidal stability | Biocompatible (BSA) | ~101% released (24h) | Not explicitly studied | Passive (EPR); active (gp60 & Ps 80 for BBB) | Enhanced cytotoxicity (lower IC50) | (35) |
| Hyaluronan oligosaccharides-coated paclitaxel-casein nanoparticles | Spherical | Not specified | A375 | ~235.3 | –17.17 | Not specified | Up to 0.1297 mg/mg casein | 93.10% | Stable at 4°C (12 days) & 37°C (3h) | Biocompatible/biodegradable | Degradation by hyaluronidase | Stable at 4°C & 37°C | CD44-mediated targeting & uptake | Enhanced antitumor activity (74.6% inhibition) | (36) |
| PEG-PLA/Zein nanoparticles | Spherical | Not specified | HeLa | < 75 | ≈ -0.4 | Not explicitly tested | Not directly provided | 51.17% – 78.14% | Stable for 7 days | Biocompatible/biodegradable | Faster at pH 5.5 vs 7.4 (96h) | pH-sensitive (faster at pH 5.5) | Efficient internalization (2-4h) | Induces apoptosis/necrosis in vivo; high anti-tumor efficacy | (37) |
| Paclitaxel-loaded polymeric micelles and PLGA nanoparticles | Spherical | NIH3T3 | 4T1 | 77 ± 13 to 159 ± 9.2 | -5.0 ± 0.31 to -25.3 ± 3.16 | Cytotoxic to NIH3T3 | 23 ± 3% to 1.4 ± 0.9% | 81 ± 15% to 45 ± 8% | Good stability | Biocompatible | 60% (PMCs) vs 22% (PNPs) in 48h | Not pH/Temp sensitive | Efficient uptake; perinuclear accumulation | Induces cytotoxicity; higher efficacy for PMCs | (38) |
| Aptamer Tethered Bio-Responsive Mesoporous Silica Nanoparticles | Spherical | NIH-3T3 | OVCAR-3, PA-1 | 72.07 - 106.6 | 27.5 - 19.43 | >90% viability (up to 100 µg/mL) | Not explicitly stated | ~40.26% | Good colloidal stability | Biocompatible/biodegradable | 93.66 ± 1.46% at pH 5.5 + 10mM GSH (72h) | GSH-responsive (redox) | MUC-1 aptamer-mediated endocytosis | Significant apoptosis (89.3% late); low $IC_{50}$ | (39) |
| Mannose-modified, GSH/ROS dual-responsive paclitaxel prodrug nanoparticles | spherical | Not explicitly tested | MCF-7, HepG2, MDA-MB-231 | 132.90 ± 1.81 | -8.65 ± 0.50 | Not explicitly tested | 13.65 ± 2.31% | 95.46 ± 1.57 | Good colloidal stability (24h) | Biocompatible/biodegradable | GSH/ROS dual-responsive | Redox-sensitive (GSH/ROS) | CD206 receptor (Mannose) targeting | 74.95% apoptosis rate; consumes ROS for activation | (40) |

| | | | | | | | | | | | | | | | |
|---|---|---|---|---|---|---|---|---|---|---|---|---|---|---|---|
| Bacterial Outer Membrane Vesicles-cloaked Sodium Caseinate-modified Zein Nanoparticles | Spherical | In vivo safety in rats | A549, HepG2 | 175.7 ± 3.6 | -17.5 ± 1.3 | Negligible cytotoxicity (blank carriers) | Not explicitly stated | >93% | Good colloidal stability (30 days) | Biocompatible/biodegradable | 8.89% in SGF; 35.84% in SIF (48h) | Stable in GI tract | Enhanced via OMV coating; adhesin/protease-mediated | Significant antitumor activity; induces cell death | (41) |
| PLGA Nanoparticles coated with polydopamine and conjugated with ATP | Spherical | JAWSII, THP-1, J774A.1, BMDM | CT26, B16F10, 4T1 | ~206 (DLS); ~100 (TEM) | ≈ -8 mV | Minimal toxicity to immune cells | PTX: 3.4 wt%; CFZ: 4.4 wt% | Not explicitly stated | Not explicitly tested | Biocompatible (PLGA) | 69.7% in 24h, 82.5% in 96h | Studies at 37°C in PBS | Very low uptake; likely functions extracellularly | Induces Immunogenic Cell Death (ICD) | (42) |
| PD-1 cell membrane-coated paclitaxel dimer nanoparticle | Spherical | RAW 264.7 | 4T1 | 203.7 | -13.6 | Little cytotoxicity | Not explicitly stated | Not explicitly stated | Good colloidal stability | Good biocompatibility | 88.67% with DTT vs negligible without (72h) | Redox-sensitive (GSH) | Efficient uptake; involves PD-1/PD-L1 binding | Enhanced cytotoxicity; induces ICD (CRT exposure) | (43) |
| PTX-loaded $TPGS_{2k}$/Gelatin-grafted Cyclodextrin/Hyaluronic Acid-grafted Cyclodextrin Nanoparticles | Spherical | In vivo model (SD rats) | HeLa | 253.57 ± 2.64 | 0.087 ± 0.005 | Not explicitly stated | 6.86 ± 0.32% | 61.77 ± 0.47% | Good colloidal stability | Biocompatible/biodegradable | ~46% at 12h, ~86% at 48h | No explicit sensitivity | HA-mediated CD44 targeting | Selective targeting via CD44 receptor | (44) |
| Zein-PEG/HA Nanoparticles | Spherical | Not specified | SKOV3 | 78.6 - 143.6 | +17.2 to -15.3 | Not tested | 1.7 ± 0.1% - 2.1 ± 0.1% | 69.7 ± 2.0% - 72.5 ± 2.1% | Stable in $ddH_2O$ at 4°C (28 days) | Biocompatible (hemolysis <3%) | 78.9% at pH 4.0 with enzym | pH-sensitive (faster with enzyme) | CD44 receptor-mediated endocytosis | Induced apoptosis (↑Caspase-3, ↑PARP); low $IC_{50}$ | (45) |

| | | | | | | | | | | | | | | |
|---|---|---|---|---|---|---|---|---|---|---|---|---|---|---|
| | | | | | | | | | | | e (144h) | | | | |
| A549 Cancer Cell Membrane-camouflaged PLGA Nanoparticles | Spherical | Not specified | A549, MDA-MB-231 | 162.60 - 169.20 | -28.40 to -29.10 | Not tested | 10.90 ± 0.06% | 83.89 ± 0.46% | Stable (PDI < 0.3) | Biocompatible/biodegradable (PLGA) | ~54% for NPs vs ~73% free (24h) | Not specified | Homotypic targeting & immune evasion (CD47) | Superior in vivo antitumor effect (73% inhibition) | (46) |
| Transferrin-decorated Pullulan-Paclitaxel Prodrug Nanoparticles (Redox-sensitive) | Spherical | BEAS-2B | B16-F10, LLC-luc | 133.5 - 162.6 | -12.6 to -13.3 | High $IC_{50}$ on BEAS-2B (~41-42 µg/mL) | ~37% | Not Applicable | Excellent colloidal stability | Biocompatible (low hemolysis) | ~75-86% with 10mM DTT vs ~23-29% without (24h) | Redox-sensitive (GSH) | TFR-mediated endocytosis & non-specific adsorption | Selective toxicity; induces apoptosis | (47) |
| PEG-coated Gold Nanoparticles conjugated with Paclitaxel | Spherical | Not tested | MCF7 | ~24 (TEM); ~123.6 (DLS) | -8.96 mV | Not tested | Up to 73.73% | Not Applicable | Good colloidal stability | Biocompatible (PEG coating) | Conjugation implies sustained release | pH-sensitive loading | PEG reduces non-specific uptake | ~45% cell death in MCF7 | (48) |
| PEGylated mesoporous silica core-shell redox-responsive nanoparticle | Oval-round | Not specified | MCF-7 | 457 (DLS) | -10.4 mV | Not tested | ~16% | ~80% | Not explicitly discussed | Biocompatible (silica) | Significantly higher/faster at 10µM GSH | Redox-sensitive (GSH) | Significantly higher uptake; likely endocytosis/pinocytosis | Induces apoptosis; higher cytotoxicity & apoptosis vs free PTX | (49) |
| Biofilm-encapsulated paclitaxel silk fibroin nanoparticles | Regular spherical | Not tested | HCT-116, A549, S180, HepG2 | 164.8 - 199.8 | -14.8 to -17.8 | Blank vector harmless to tumor cells | 8.74% | 75.21% | Stable at 4°C (6 months) | Biocompatible (silk fibroin, OMVs) | Sustained; OMV coating slows gastric release | Sensitive to gastric acid (pH 1.2) | Different mechanisms; OMVs engulfed | Induces apoptosis; passive tumor targeting (EPR) | (50) |
| Mucoadhesive nanoparticles from AmPAS- | Spherical | Not specified | OE33, OE19 | 170.5 - 187.1 | +25 mV | Not tested | PTX weight percent | 60% - 100% | Stable for 1 month | Biocompatible/biodegradable (PLA, PAS, PGC) | ~50% released over 4-28 days | Not explicitly tested | Rapid uptake, saturating at 12-24h | Cytotoxic to cancer cells; IC50: | (51) |

| | | | | | | | | | | | | | | | |
|---|---|---|---|---|---|---|---|---|---|---|---|---|---|---|---|
| PLA block copolymer | | | | | | | loading: 20% | | | | | | | 1.68-12.8 ng/mL | |
| Palmitic acid-modified human serum albumin paclitaxel nanoparticles | Uniform spheres | Not specified | 4T1 | 109.9 - 116.5 | -20.4 to -32.6 | Not significant to RAW264.7 | Not specified | Not specified | Stable at 4°C and 37°C (6 days) | Biocompatible (HSA-based) | Macrophages release ~10x more PTX than HSA NPs | Not specified | Cell-type dependent endocytosis (clathrin, lipid raft, scavenger-A) | Selective to cancer cells; induces M1 polarization | (52) |
| Paclitaxel prodrug nanoassemblies (Nanofibers/Nanoparticles) | Nanofibers, Spherical nanoparticles, Nanorods | L929, NIH 3T3 | HeLa, B16F10, 4T1 | 18.0 ± 4.9 to 287.7 ± 10 | -27.3 to -33.8 | Lower toxicity to normal cells | Up to 26.5 wt% (co-assembly) | Not explicitly provided | Stable at 4°C for one month | Good biosafety in vivo | Rapid in DTT/$H_2O_2$; more efficient than controls | Temperature-sensitive morphology (>25°C); redox-sensitive | Enhanced uptake & release in high GSH/$H_2O_2$ cells | Selective toxicity; induces apoptosis; microtubule disruption | (53) |
| Polycaprolactone/Chitosan Nanofibrous Scaffold co-loaded with Selenium NPs and PTX | Spherical (Se NPs), Ribbon-like Nanofibers | Human Dermal Fibroblast | A375 Melanoma | Se NPs: ~124; Scaffold: 253 ± 35 | Se NPs: -10.7 mV | Low cytotoxicity to HDF (<15%) | 5 wt% (combined) | Not explicitly provided | Scaffold stable at 4°C | Highly biocompatible (low hemolysis <2%) | PTX: 73 ± 5.7%; Se NPs: 93 ± 4.2% (120h) | Not explicitly mentioned | Not explicitly mentioned | High selective toxicity (>90% cytotoxicity, >85% apoptosis) | (54) |
| Folic Acid-Modified Polydopamine-Paclitaxel-Loaded Poly(3-hydroxybutyrate-co-3-hydroxyvalerate) Nanoparticles | Spherical | L02 | HepG2 | 101.4 ± 5.4 | -29.3 ± 2.2 | >94% viability at 1000 µg/mL (carrier) | Not explicitly provided | 71.35% ± 2.53% | Stable in PBS, FBS, HSA (72h) | Highly biocompatible (low hemolysis) | 83.2% at pH 5.0 vs 21.5% at pH 7.4 (120h) | pH-sensitive (acidic TME/lysosomes) | Folate receptor (FOLR1)-mediated endocytosis | Higher cytotoxicity (IC50=42.34 µg/mL) vs free PTX | (55) |

| | | | | | | | | | | | | | | | |
|---|---|---|---|---|---|---|---|---|---|---|---|---|---|---|---|
| Poly(lactide-glycolide) nanoparticles | Spherical | In vivo safety in rats | U87EGFRwt | 216 ± 0.8 (DLS); 191.9 ± 10.7 (TEM) | −16 ± 2 | No toxicity in animal study | ~98% | Not explicitly stated | Stable at −20 °C | Biocompatible (PLGA) | ~30% over 20 days | Not sensitive | Brain delivery (IN/IV); possible BBB penetration | Anti-proliferative; apoptosis implied | (56) |
| Hyaluronic acid-coated polylactic acid-paclitaxel prodrug nanoparticles | Spherical | Not specified | SKOV3 (CD44+), A2780 (CD44-) | ~40-50 nm | Not specified | Not tested | Not explicitly stated | Not explicitly stated | Not specified | Biocompatible/biodegradable (PLA, HA) | ~19% for HA-PLA-PTX vs ~80% Taxol (24h) | Not specified | HA-CD44 receptor-mediated in CD44+ cells | Induces apoptosis & G2/M arrest; higher toxicity in CD44+ cells | (57) |
| DBCO-functionalized Paclitaxel-loaded PLGA-b-PEG Nanoparticles carried by Mesenchymal Stem Cells | Spherical | Human Bone Marrow-derived MSCs | KPC, PANC-1 | 276 ± 3.9 | -17.6 ± 2.2 | Nano-MSCs maintained ≥80% viability | 24.5 ± 2.2% | 63.1 ± 3.7% | Not specified | Biocompatible/biodegradable (PLGA) | ~90% cumulative over 14 days; burst ~17% (1h) | Not specified | Dual: Endocytosis into MSCs & surface conjugation | Significant in vitro cytotoxicity & in vivo efficacy | (58) |
| Poly(Lactic-co-Glycolic Acid)-block-Polymer dual redox-responsive nanoparticles | Spherical | Not specified | CT26, LLC | 176.1-262.6 | -21.3 to -24.5 | Not tested | 13.82% | 82.96% | Stable in PBS (14 days) | Biocompatible (hemolysis <5%) | Faster/complete in DTT/$H_2O_2$; 19% in blank PBS (24h) | Redox-sensitive (ROS/GSH) | High cellular uptake via endocytosis | Selective in high ROS/GSH TME; higher cytotoxicity vs free PTX | (59) |
| Hyaluronic Acid-Human Serum Albumin-Indocyanine | Spherical | 293 | HeLa, MCF-7, U14 | 149.2-163.7 | -8.7 to -10.3 | Low cytotoxicity on 293 cells | Not explicitly stated | ICG 86-96%; PTX 90-98% | Good stability at 4°C and 25°C | Biocompatible/biodegradable | Sustained; 0.3% PTX released | NIR laser for PTT/PDT | CD44-mediated endocytosis in CD44+ cells | Selective to CD44+; induces apoptosis/necrosis via | (60) |

| | | | | | | | | | | | | | | | |
|---|---|---|---|---|---|---|---|---|---|---|---|---|---|---|---|
| Green-Paclitaxel Nanoparticles | | | | | | | | | (one week) | | (HSA-ICG-PTX@HA) | | | Chemo/PTT/PDT | |
| PLGA and PLGA-PEG nanoparticles | Spherical (some worm-like) | MRC-5 | HeLa, SKOV-3 | 179–290 | -13 to +2 | Lower cytotoxicity in MRC-5 | Up to 7.3 wt% | 64–95% | Predicted by COSMO-RS; PEGylation improves solubility | Biocompatible/biodegradable (PLGA) | Slower from PLGA-PEG vs PLGA NPs | Not explicitly studied | Not explicitly studied | Higher toxicity in cancer cells vs normal cells | (61) |
| Ascorbic acid-conjugated polycaprolactone polymeric nanoparticles | Spherical | Not specified | Not specified | 114.7 - 135.6 | -27.6 to +18.3 | Minimal alteration in nasal mucosa; biocompatible | 35.3 ± 0.38% | 97.3 ± 0.41% | Stable at 4–8°C and 25°C (3 months) | Biocompatible/biodegradable (PCL) | 96.3% at pH 5.5 (72h) | pH-sensitive (higher at acidic pH) | Enhanced brain uptake via SVCT2/GLUT1 | Not explicitly studied (focus on targeting/PK) | (62) |
| Paclitaxel-loaded Poly(lactide-co-glycolide) Nanoparticles | Not specified | Not specified | FaDu | 71.20 ± 2.23 | -12.6 ± 0.45 | Not specified | Not explicitly mentioned | 92.3 ± 5.567% | Not specified | Biocompatible/biodegradable (PLGA) | Controlled release properties mentioned | Not specified | Enhanced cellular uptake via endocytosis | Induces higher apoptosis; G1/S arrest; multi-omics reveals disruption | (63) |
| Folate-engineered PEGylated Zein Nanoparticles | Spherical | Not specified | HeLa | 87.6 - 160 | -13.2 to -4.5 | Not specified | 3.96 - 4.17% | 83.3 - 87.6% | Stable in serum (72h), SGF, SIF | Biocompatible/biodegradable (Zein) | Controlled release properties mentioned | Stable in GI pH & 37°C | Folate receptor-mediated endocytosis | Not explicitly studied (focus on oral bioavailability) | (64) |
| Dual sensitization anti-resistant nanoparticles (based on | Spherical | Not specified | MCF-7, MCF-7/adr | 68.1 - 108.5 | -15.9 to -14.3 | Not specified | Not specified | >95% (PTX); ~80% (Ce6) | Stable in saline and 50% | Favorable biocompatibility | 0.5 - 6.0% released at 48h | Not specified | Enhanced uptake via endocytosis | Induces apoptosis via multiple pathways; | (65) |

| | | | | | | | | | | | | | | | |
|---|---|---|---|---|---|---|---|---|---|---|---|---|---|---|---|
| HA-α-TOS and Ce6-$TPGS_{1000}$) | | | | | | | | | FBS (48h) | | | | | synergistic PDT/chemo | |
| SPION@Cs-PTX-PEG-FA (Superparamagnetic iron oxide nanoparticles) | Spherical / Nearly Cubic | MEF-1 | WEHI-164 | 31.89 - 102.6 | -21.8 to -47.5 | >90% viability at 30 µg | 15.28 ± 0.5% | 84.7 ± 0.19% | Good physical stability | Favorable biocompatibility | pH-dependent (pH 2.0-8.0) | pH-sensitive | FA receptor-mediated endocytosis | Selective; induces apoptosis (~75%); upregulates pro-apoptotic genes | (66) |
| UA-PTX NPs (Ursolic Acid self-assembled nanoparticles co-assembled with Paclitaxel) | Spherical | HCMEC/D3 (BBB model) | U87MG | 160 - 175 | -10.8 to -8.78 | Excellent biocompatibility in vivo | 25.1% | Not explicitly stated | Strong stability in PBS (7 days) | Excellent biocompatibility in vivo | ~52% at 12h, ~83% at 72h | Not specified | Clathrin-mediated endocytosis (crosses BBB) | Enhances PTX-induced apoptosis; suppresses P-gp | (67) |
| Transferrin-tethered fluorescent organic nanoparticles | Spherical | HEK-293 | HeLa, MCF-7 | 60–80 - ~90 | ≈ -15 | ~70% viability (200 µg/mL PTX) | ~39% (PTX) | ~64% (PTX) | Stable over 7 days | Excellent biocompatibility | ~90% at pH 7.4, ~95% at pH 5.5 (48h) | pH-sensitive (higher at acidic pH) | TfR-mediated endocytosis | ~2.9x higher cytotoxicity in TfR+ cells; induces apoptosis | (68) |
| Paclitaxel-β-cyclodextrin inclusion complex-capped gold nanoparticles | Predominantly spherical | Not specified | MDA-MB-231 | ~43 | Not specified | Not evaluated | Highest at 1:2 PTX:β-CD | Highest at 1:2 molar ratio | High colloidal stability at pH 7.4 | Biocompatible (β-CD, AuNPs) | pH-responsive behavior at pH 5.0 | pH-sensitive (stable at 7.4) | Enhanced via β-CD/AuNPs; EPR effect | Significant apoptosis (~70%); cytoskeletal disruption | (69) |
| Platelet membrane-coated, paclitaxel-loaded superparamagnetic iron oxide nanoparticles | Spherical | RBCs (hemolysis assay) | MCF-7; 4T1 | ~150 | ~ -25 | Hemolysis <5% at 100 µg/mL | 14.5% | 95.5% | Good colloidal stability | Hemocompatible | 63% at pH 5.5, 47% at pH 7.4 (72h); AMF enhances | pH-sensitive; AMF-induced hyperthermia | Enhanced via platelet membrane targeting (3.1x higher) | $IC_{50}$=5 µg/mL (no AMF), 1 µg/mL (with AMF); apoptosis | (70) |

| | | | | | | | | | | | | | | | |
|---|---|---|---|---|---|---|---|---|---|---|---|---|---|---|---|
| Zein protein-based nanoparticles | Spherical | Not tested | HEY, COV362 | 158 | -31 | Not applicable | 3.84% | 40% | Stable (negative zeta potential) | Biocompatible/biodegradable (Zein) | Slightly faster at pH 5.5 than 7.4 | pH-sensitive (increased at acidic pH) | Efficiently internalized to cytoplasm | Nanozein reduces ROS; NanoPTX induces higher apoptosis vs free PTX | (71) |
| Layer-by-layer acetate-coated PLGA nanoparticles | Spherical | Not tested | LNCaP | 114.4 ± 7.6 | Not reported | Not tested | ~2.7% w/w | 86.74 ± 2.22% | Stable (sodium acetate coating) | Biocompatible/biodegradable (PLGA) | Zero-order; Case II transport | Not explicitly tested | Hypothesized active targeting via ethyl phenylphosphinate (PSMA ligand) | Dose-dependent cytotoxicity; studied viability | (72) |
| Folate-functionalized mesoporous silica nanoparticles | Spherical | Human Dermal Fibroblast | MCF-7 | 140 ± 6 | −29.2 ± 1.5 | High $IC_{50}$ (>50 µg/mL) | 11.3 ± 0.8% | 89.5 ± 1.7% | Stable in biological fluids | Biocompatible (no significant toxicity in vivo) | 88.7% cumulative for F6 (48h) | Not explicitly mentioned | Caveolae-mediated endocytosis (68%); enhanced by folate targeting | Induced apoptosis/necrosis; high selective toxicity | (73) |
| Paclitaxel-loaded PLGA nanoparticles | Spherical | MCF-10A | MCF-7 | 85.54 ± 0.64 | -27.8 ± 2.76 | Minimal insignificant cytotoxic effects | Not explicitly stated | 59% | Not explicitly stated | Biocompatible/biodegradable (PLGA) | >80% after 72h; biphasic | Not explicitly stated | High uptake (>98%) via Macropinocytosis | Induces mitotic arrest & apoptosis; high efficacy vs low normal toxicity | (74) |
| Magnetic Core-Shell $Fe_3O_4@mSiO_2$-Amine-Folic Acid Nanocomposites | Spherical | Not Tested | MCF-7 | 20.2 - 27.81 | -14.1 | Not Evaluated | 11.38% | 44% | Improved stability vs free PTX | Good biocompatibility (73.8% viability at 1200 µg/mL) | 80.1% at pH 5.5 vs 53.2% at pH 7.4 | pH-sensitive (higher at acidic pH) | Magnetic & folate receptor targeting | Induces apoptosis & ferroptosis; increases ROS; inhibits GPX4 | (75) |
| Microfluidically-fabricated, | Spherical / | Not Tested | Not Tested | ~147-193 | -5.5 to -11 | Not Evaluated | 6.5% - 6.8% | 88% - 91% | Good physical stability | Good biocompatibility, | DPPC release % > | Not explicitly tested | Inferred passive targeting | Not evaluated | (76) |

| | | | | | | | | | | | | | | | |
|---|---|---|---|---|---|---|---|---|---|---|---|---|---|---|---|
| paclitaxel-encapsulated liposomal nanoparticles | Circular | | | | | | | | at 4°C/25°C | biodegradability | DMPC release % (72h) | | | | |
| Paclitaxel encapsulated in 1,2-distearoyl-sn-glycero-3-phosphoethanolamine-polyethylene glycol 2000-pyridylboronic acid modified polymeric nanoparticles | Rod-like with spherical protrusions | AML 12 | 4T1 | 189.0 ± 3.5 | -25.4 ± 0.8 | Low cytotoxicity on AML12 ($IC_{50}$ = 9.49 mg/mL) | 48.75% | 96% | Stable in physiological media (12h) | Hemolysis <5%; biodegradable | ~93.2% in 120h | Enhanced uptake at pH 6.5 vs 7.4 | BPA-sialic acid binding; transcytosis via ER-Golgi | Higher cytotoxicity ($IC_{50}$=0.95 µg/mL) | (77) |
| PTX prodrug with acrylic acid, assembled with DSPE-PEG2000 into nanoparticles | Spherical | L929, NIH 3T3 | 4T1, B16-OVA | 142 ± 2.3 to 184 ± 7.2 | −26.3 ± 3.7 to -33.0 ± 4.1 | Reduced systemic toxicity in vivo | 20.6 ± 0.8% - 20.8 ± 0.9% | 72.5 ± 7.8% - 75.5 ± 4.8% | Stable in 5% glucose, 0.9% NaCl; 1 week at 4°C | Biocompatible and biodegradable via cysteine-triggered release | >90% within 6h with cysteine | Not explicitly sensitive | Endocytosis via endosome/lysosome | Induces ROS, GSH depletion, apoptosis, ferroptosis | (78) |
| Peptide-based nanoassembly (PTX@CPG) | Spherical (before MMP-2), nanofibers (after) | Not explicitly stated | 4T1, MCF-7/Taxol | 83.47 ± 4.74 | −1.48 | Hemolysis <5% at 5000 µg/mL; in vivo safety | Not explicitly provided | Not explicitly provided | Stable at 25°C/37°C, different pH, 10% FBS | Biocompatible (in vivo safety) | 80.50 ± 5.38% with MMP-2 at pH 6.5 (4h) | Enzyme-responsive (MMP-2) | Enhanced via MMP-2-triggered shape change | Induces ROS, ferroptosis, apoptosis; inhibits GPX4/P-gp | (79) |
| Self-assembled peptide-paclitaxel conjugate | Spherical | NCM 460 | HCT116, RKO | 82.1 - 100 | Not provided | Lower cytotoxicity vs. cancer cells | Not provided | Not provided | Stable in PBS, culture medium, FBS (7 days) | Biocompatible; reduced systemic toxicity | 79.4% in HCT116 cells vs ~8% | Not explicitly pH/temp-sensitive | Enhanced via P-LPK targeting | Induces apoptosis; selective toxicity | (80) |

| | | | | | | | | | | | | | | |
|---|---|---|---|---|---|---|---|---|---|---|---|---|---|---|
| nanoparticles | | | | | | | | | | | in PBS (48h) | | | | 
| Paclitaxel-loaded hyaluronic acid-polyethylene glycol-β-cyclodextrin oxidation-responsive prodrug nanoparticles | Spherical | HUVECs | A549, MCF-7 | 457.3 | -19.1 | Very low toxicity (~100% viability) | ~17.6% (DLC) | 90.60% | Stable (5 days, 10% FBS, dilution) | Good hemocompatibility (hemolysis < 2%) | >92% at pH 5.0 + $H_2O_2$ vs ~55% without (52h) | pH & oxidation-sensitive ($H_2O_2$) | CD44 receptor-mediated (HA) endocytosis | 83.4% apoptosis; G2/M arrest (1.56% to 35.00%) | (81) |
| Paclitaxel-loaded silver nanoparticles | Spherical | WI-38 | MCF-7, A549, C6 | 2.32–5.61 (AgNPs); 24.36–58.77 (AgNPs-PTX) | -47.3 to -25.4 | Low toxicity in WI-38; SI >3 | Not measured | Not measured | Good colloidal stability | Biocompatible | Not explicitly stated | Not explicitly stated | Enhanced uptake for AgNPs-PTX | Higher apoptosis & DNA fragmentation; selective toxicity | (82) |
| Ultra-small $Fe_3O_4$ nanoparticles coated with PLA-PEG and loaded with paclitaxel | Spherical | Not specified | MDA-MB-231 | ~52.7 (DLS); ~8 (TEM after loading) | -50.2 | Not tested | 6.74% | 72% | Good colloidal stability (30 days) | Biocompatible (PEG, PLA) | ~37% at pH 5.5 vs ~33% at pH 7.4 (72h) | Not pH-sensitive | Uptake via endocytosis | Induces G2/M arrest, apoptosis (~46.3%) | (83) |
| Paclitaxel-loaded ZIF-8 metal-organic framework nanoparticles modified with peptide dimers | Angular dodecahedra (PTX@ZIF-8); after modification less defined | Not tested | Lncap | ~107.4 - 126.1 | +31.5 to -12.3 | Not tested | 12.80% | 56% | Good stability in PBS at 4°C (7 days) | Biocompatible/biodegradable (ZIF-8) | ~60% at pH 5.5 within 16h | pH-sensitive (accelerated at pH 5.5) | Di-peptide targeting PSMA on Lncap | Induces apoptosis (56.33%); inhibits migration/proliferation | (84) |

| | | | | | | | | | | | | | | | |
|---|---|---|---|---|---|---|---|---|---|---|---|---|---|---|---|
| Genetically engineered albumin-binding chimeric polypeptide nanoparticle loaded with paclitaxel | Spherical micelles | Not tested | MDA-MB-231, PC3, SKOV-3, CT26 | ~44-52 ($R_h$) | Not explicitly provided | Not tested | ≈3.4% wt/wt | Not explicitly provided | Excellent stability (lyophilized ≥1 year) | Biocompatible (ELP base) | >75% at pH 5.3 (12h) vs <25% at pH 7.4 (48h) | pH-sensitive (hydrazone linker) | Albumin-mediated transport (gp60, SPARC, EPR) | High cytotoxicity; tumor regression in vivo | (85) |
| Boronated chitosan/alginate nanoparticles | Spherical | Not specified | Cervical cancer (focus on mucoadhesion) | 175 - 388 | -37.0 to +38.5 | Not evaluated | ~332.3 µg/mg | 93.9–99.8% | Colloidal stability inferred | Biocompatible/biodegradable (chitosan, alginate) | 7.0% to 34.7% release (6h) | Designed for mucoadhesion at vaginal pH (~4.5) | Not studied | Not evaluated | (86) |
| Poly(N-isopropylacrylamide)-based polymer nanoparticles | Not specified | Not used | Colon 26 NL-17 | ~80–150 (37°C) | Not provided. | Not tested. | ~0.15 nmol/mg NP | ~40% to >70% | NPs swell below LCST (25°C) | Not explicitly tested; PEG suggested | PTX released upon cooling from 37°C to 25°C | Temperature-sensitive (LCST ~32°C) | Not studied directly | Not studied; cytotoxicity of released PTX measured | (87) |
| Hyaluronic acid-based conjugates self-assembled nanoparticles with thioether linkage | Near spherical | HUVECs | A549, MCF-7 | ~388.3 | −19.0 | Non-toxic to HUVECs | ~1 mg/mL (solubility enhancement) | Not explicitly quantified | Stable in water (5 days), 10% FBS (72h) | HA biocompatible; hemocompatible (hemolysis <2%) | ~98% at pH 5.0 + 10 mM $H_2O_2$ (52h) | pH & redox ($H_2O_2$) dual-sensitive | HA-mediated active targeting via CD44 receptor | Selective to cancer cells; induces apoptosis & G2/M arrest | (88) |
| Polymeric nanoparticles of TPGS-b-PCL loaded with paclitaxel | Spherical | HBL 100 | MCF-7 | 132 ± 15 | –30.3 ± 2.4 | >80% viability (blank) | 4.99 ± 0.33% | 97.1 ± 1.0% | Stable at 4°C for 1 month | Biodegradable (PCL, TPGS) | 5.3 ± 0.4% released over 1 month | Not reported | Effective internalization; TPGS enhances uptake | Induced apoptosis; $IC_{50}$ decreases over time | (89) |
| Chitosan-coated magnetic iron oxide | Spherical | L929 | MCF-7 | 166.40 ± 4.90 | Not reported | $IC_{50}$ = 213.54 µg/mL in L929 | 88.28 ± 2.64% | 96.70 ± 2.90% | Not explicitly reported | Biocompatible | 93.50% at pH 5.5 in 24 | pH-sensitive (higher | Quantitative uptake; likely endocytosis | Selectivity Index=2.12; | (90) |

| | | | | | | | | | | | | | | | |
|---|---|---|---|---|---|---|---|---|---|---|---|---|---|---|---|
| nanoparticles with METAC polymer network | | | | | | | | | | | h; pH-dependent | at pH 5.5) | + magnetic targeting | apoptosis confirmed | |
| Human Serum Albumin–Polydopamine-coated Paclitaxel Dimer Self-assembled Nanoparticles | Spherical | Not tested | B16F10, A549 | ~100 - 261 | -60.4 to -9.8 | Not tested | Not specified | Not specified | Not explicitly discussed | Enhanced biocompatibility (HSA coating) | 70.74 % with $H_2O_2$ + NIR (72h) | pH-sensitive; NIR enhances release | Efficient uptake; likely ATP-dependent endocytosis | ROS-responsive; induces apoptosis; enhanced by NIR | (91) |
| Plasma complex component-functionalized manganese-doped mesoporous silica nanoparticles | Spherical | Not specified | C6 | 109.3 - 142.7 | -31.8 to -28.27 | Not tested | 15.2 ± 1.35% | Not specified | Not explicitly discussed | Improved biocompatibility (plasma functionalization) | 84.1% at pH 5.0 vs 53.7% at pH 7.4 (24h) | pH-sensitive (accelerated in acidic TME) | Plasma component-mediated targeting | Induces oxidative stress, apoptosis (mitochondrial) | (92) |
| M1 macrophage membrane-coated PLGA nanoparticles co-loaded with paclitaxel and β-elemene | Spherical | Not specified | Hela, CaSki | ~140 | ~ -30 | Not tested on normal cells | ~8% | ~80% | Excellent colloidal stability (7 days) | Biocompatible/biodegradable (PLGA) | Sustained over 96 h | Not pH/Temp sensitive | Enhanced via M1 membrane coating | Induces apoptosis via PI3K/Akt inhibition; modulates macrophage polarization | 10.1016/j.ijpx.2024.100276 |
| Polydopamine-capped bimetallic oxide nanoparticles loaded with | Irregular to Core-shell | NIH 3T3 | MCF-7 | 60 - 187 | -25 ± 0.92 to -31 ± 1.34 | >82% viability at 250 µg/mL | 16.8 ± 0.62% | 82.3 ± 2.34% | Good colloidal stability (30 days) | Biocompatible (low hemolysis <6.2%) | 73.1% at pH 5.0 vs 26.3% at pH 7.4 (120h) | pH-sensitive | FA-mediated active targeting to folate receptors | Induces ROS, mitochondrial loss, apoptosis | (93) |

| | | | | | | | | | | | | | | | |
|---|---|---|---|---|---|---|---|---|---|---|---|---|---|---|---|
| paclitaxel and folic acid | | | | | | | | | | | | | | | |
| Hyaluronic acid-coated glutathione-responsive chitosan-based nano-prodrug | Spherical | RBCs (hemolysis assay) | 4T1 | ~105 | +27.8 ± 2.16 | TPE-CS >90% viability | 29.32% | Not explicitly mentioned | Excellent colloidal stability (48h) | Biocompatible (hemolysis <5%) | ~80.35% with 10 mM GSH vs ~17.55% without (24h) | GSH-dependent (redox) | CD44-mediated endocytosis (HA) & electrostatic | Higher cytotoxicity than PTX; induces apoptosis | (94) |
| Peptide-drug conjugate nanoparticles (PTX-SM-TAR) | Spherical | EA.hy926 | 4T1-mCherry-Luc, HUVEC | ~94.70 ± 1.87 | +14.53 ± 0.31 | Low toxicity (linker SM); PTX-SM-TAR similar to free PTX at high conc. | Not applicable | Not applicable | Stable self-assembly | Biocompatible (TAR peptide) | ~52-57% with esterase vs ~35-40% without (48h) | pH & esterase-sensitive | NRP-1 receptor-mediated endocytosis (A7R) | Selective delivery to NRP-1+ cells; induces apoptosis | (95) |
| Chlorotoxin-functionalized mesoporous silica nanoparticles | Spherical | Not specified | U87 | 311 ± 55 - 374 ± 15 | -33 to -40 | Not specified | 17.2 - 79.2 mg/g | Not specified | Not specified | Biocompatible (MSNs) | 80% release in 4h (CHX-PTX@BMPH-MPMSN at pH 5.0) | pH-sensitive (hydrazone linker) | Endocytosed by U87 cells | Higher toxicity despite lower uptake; PTX release in acidic endosomes | (96) |
| HSA-modified PLGA NPs co-loaded with Paclitaxel and Chlorin e6 | Spherical | HEK-293 | B16F10, FaDu | 160–180 | -11.05 ± 1.12 | No significant cytotoxicity | PTX: 3.06 ± 0.25%; Ce6: 5.39 ± 1.15% | 70% for both | Stable at 4°C for 30 days | Biocompatible (low hemolysis <10%) | Ce6: 78% at pH 4.6 (48h); PTX: 44% at pH 7.4 with irradiat | pH-sensitive (higher at acidic pH 4.6) | HSA-mediated active targeting (SPARC/gp60) | Selective; induces ROS, apoptosis, G2/M arrest; synergistic | (97) |

| | | | | | | | | | | | | | | | |
|---|---|---|---|---|---|---|---|---|---|---|---|---|---|---|---|
| | | | | | | | | | | | ion (48h) | | | | |
| PLGA-based nanoparticles with polydopamine coating and cRGDyK peptide | Spherical | Not specified | 4T1, A549, HeLa, MCF-7 | 134.5 - 137.6 | -15.63 to -8.20 | Not tested | Not explicitly stated | 81.72% - 87.31% | Amorphous PTX; good stability | Biocompatible/biodegradable (PLGA, PDA) | >90% at pH 5.2; sustained at pH 7.4 | pH-sensitive (PD coating) | Enhanced uptake via integrin αvβ3 targeting (RGD) | Higher cytotoxicity in integrin-high cells; apoptosis | (98) |
| Dendritic mesoporous organosilica nanoparticles coated with PDA and CNC. | Spherical | Not tested. | A549 | ~105 | –22.5 | Not tested | Not specified | Not specified | Structure stable under physiological pH | Biocompatible (DMONs, PDA, CNC) | ~80.59% at pH 5.5 vs ~18.65% at pH 7.4 (85h) | pH-sensitive (PDA coating) | Enhanced via PDA-mediated cell adhesion | ROS generation increased; 63.78% apoptosis rate | (99) |
| Paclitaxel-loaded PLGA nanoparticles coated with a gold half-shell and cyRGDfk peptide | Spherical | Not tested | HeLa, MDA-MB-231 | ~98 ± 10 (SEM); ~138–144 (DLS) | –20.9 to -16.1 | Not tested | Not explicitly stated | >90% | Stable under physiological conditions | Biocompatible/biodegradable (PLGA) | ~92% with NIR vs ~49% without (10 days) | Temperature-sensitive (NIR 808nm) | cyRGDfk targeting integrins αvβ3/αvβ5 | Combined chemo-PTT reduces viability to 23-31% | (100) |
| Polymeric liposomes based on N-succinic anhydride and D-fructose co-conjugated chitosan | spherical | Caco-2 cells | 4T1 | 128–156 | -25.4 ± 5.13 to -38.10 ± 0.65 | >90% viability (blank carriers) | 2.35% ± 0.05% | Not explicitly given | Not explicitly discussed | Biocompatible/biodegradable | Slower in SGF/SIF vs PTX-Lip | pH-sensitive (due to NSC) | Enhanced via MCT/GLUT transporters | Higher cytotoxicity (IC50=1.18 µg/mL) | (101) |
| Prodrug nanoassemblies / Self-assembled nanoparticles from LA- | Spherical | Not specified | HepG2, H22 | ~200 | -13.68 | Hemolysis <5% | 3.91% | Not specified | Not explicitly discussed | Biocompatible/biodegradable | 97% at pH 5.0 vs 41% at pH 7.4 (72h) | pH-sensitive (faster in acidic pH) | ASGPR receptor-mediated in HepG2 | Higher cytotoxicity to HepG2; in vivo inhibition | (102) |

| | | | | | | | | | | | | | | | |
|---|---|---|---|---|---|---|---|---|---|---|---|---|---|---|---|
| PEG-PTX copolymer | | | | | | | | | | | | | | | |
| Paclitaxel-loaded π electron-stabilized polymeric micelles | Spherical | In vivo toxicity in mice | Patient-derived TNBC (PDX) | ~70-80 | Not Reported | Good in vivo tolerability | 7.5 mg/mL PTX per 30 mg/mL polymer | ~80% | Stable upon formulation and cryopreservation | Biocompatible (HPMA, PEG) | Sustained over 72h in sink conditions | Not investigated (focus on cryo-stability) | Not investigated | Increased cleaved caspase-3 in tumors | (103) |
| Peptide-based, folate-targeted, PEGylated polyurethane nanocarriers | Spherical | L929 | HeLa | 153 - 251 | -13.4 to -21.4 | No toxicity to L929 | 34% - 44% | 79% - 86% | Low CMC (0.024 mg/mL) indicates stability | Hemocompatible; polymers biodegradable | ~99% at pH 5.5 vs ~40% at pH 7.4 (72h, micelles) | pH-sensitive (accelerated at pH 5.5) | Folate receptor-mediated endocytosis | Targeted carriers show superior cytotoxicity vs free PTX | (104) |
| Paclitaxel-loaded Polymeric Nanocapsules (Pluronic F127-based) | Spherical | Not specified | SKOV-3 | ~18 ± 1 (DLS); ~23 ± 4 (FESEM) | Not reported | No significant cytotoxicity (bare) | 1.8 ± 0.6 % | 83.8 ± 4.7 % | Colloidally stable for 4 months | Bare nanocapsules non-toxic | ~47% after 48h vs 100% free PTX in 4h | Not specified | Enhanced tumor accumulation (EPR) | Increased caspase expression; nuclear fragmentation | (105) |
| Paclitaxel-loaded Thermosensitive Hydrogel containing Paclitaxel Nanoparticles | Spherical (for PTXNp) | Not specified | MCF-7 | 209.43 ± 1.87 | Not specified | No significant cytotoxicity (blank hydrogel) | High drug entrapment (76% w/w) | Not specified | Stable sol-gel transition | Biodegradable in acidic conditions | ~83% cumulative from gel at pH 7.4; faster at pH 6.5+HAase | Thermoresponsive; pH-sensitive | Local retention (depot); NP penetration | Significant antitumor activity; reduced systemic toxicity | (106) |
| Paclitaxel-loaded MF59 Nano-emulsion | Spherical | HDF | MCF-7 | 119.7 ± 37.30 | -2.3 | IC50 of PTX-MF59 against HDF: 30.17 µg/mL | 4.4 % | 88% | Physically stable (low PDI) | Biocompatible (squalene, Tween 80, Span 85) | >80% by day 26; burst 42% in 2 days | Not specified (23°C) | Not explicitly detailed | PTX-MF59 more cytotoxic/selective to MCF-7 vs HDF | (107) |

| | | | | | | | | | | | | | | | |
|---|---|---|---|---|---|---|---|---|---|---|---|---|---|---|---|
| Folate-decorated alginate-polydopamine modified paclitaxel/Zn-doped CuO nanocomplex | Spherical | NIH 3T3 | MCF-7 | 196 ± 5.01 | −31.4 ± 1.54 | >85% viability at 24h/48h | 18.54 ± 2.31 % | 75.2 ± 1.54 % | Colloidally stable in PBS, DMEM, FBS (7 days) | Biocompatible/biodegradable | 72% at pH 5.0 vs 23% at pH 7.4 (72h) | pH-sensitive (higher at pH 5.0–6.0) | Folate receptor-mediated endocytosis in MCF-7 | Induces ROS, mitochondrial loss, apoptosis; selective | (108) |
| Paclitaxel-curcumin nanocomposite core stabilized with PVP | Spherical | BEAS-2B | A549 | ~150 | 0.28 ± 0.14 | $IC_{50}$ on BEAS-2B: 14.10 ± 4.34 ng/mL | PTX: 9.34%; CUR: 7.20% | PTX: 99.83%; CUR: >99.99% | Colloidal stability 4 days; solid powder stable 1 year | Biocompatible (PVP, CUR) | Not explicitly studied | No pH/temperature sensitivity reported | Clathrin-mediated endocytosis | Selective toxicity to cancer cells (lower $IC_{50}$ in A549) | (109) |
| Folate-decorated alginate-polydopamine capped zinc-doped copper oxide nanoparticles loaded with paclitaxel | Spherical | NIH 3T3 | MCF-7 | 196 ± 5.01 | −31.4 ± 1.54 | >85% cell viability at 48 h (blank) | 18.54 ± 2.31 % | 75.2 ± 1.54 % | Colloidally stable (7 days) | Biocompatible/biodegradable | ≈72% at pH 5.0 after 72h | pH-sensitive (accelerated at acidic pH) | Folate-receptor-mediated endocytosis | Selective toxicity via ROS generation, apoptosis | (108) |
| Polyphenol-modified CuO nanorods capped by kappa-carrageenan, functionalized with folic acid, loaded with Paclitaxel | Rod-shaped (CuO NPs), spherical after coating | NIH 3T3 | MCF-7 | 188 ± 5.02 | –26.1 ± 1.23 | >90% viability at 80 µg/mL | 13.2 ± 0.22% | 84.58 ± 1.85% | High physiological stability | Biocompatible (hemolysis <5%) | ~79% at pH 5.0, ~17% at pH 7.4 over 72h | pH-sensitive (higher at acidic pH) | Folate receptor targeting | Induces ROS production, apoptosis (40.25%) | (110) |
| Amphiphilic conjugate nanoparticle | Near spherical | HUVECs | HeLa, A549 | ~395.2 | -15.2 | ~90% viabilit | Up to 193.56-fold | 80.65% | Stable in PBS (5 | Biocompatible/biodegrada | ~90% in 52h | faster release | CD44 receptor- | Apoptosis rate ~70.7%; | (111) |

| | | | | | | | | | | | | | | | |
|---|---|---|---|---|---|---|---|---|---|---|---|---|---|---|---|
| s based on hyaluronic acid and cyclodextrins | | | | | | y (HP blank) | solubility enhancement | | days); stable upon dilution | ble (HA, CDs) | at pH 5.0 | in acidic pH | mediated endocytosis | G2/M arrest increased | |
| Superparamagnetic iron oxide nanoparticles coated with conjugated linoleic acid and CTT peptide | Quasi-spherical | HMEC-1 | A549 | 99.4 ± 2.0 | -31.8 ± 0.5 | Not tested | ~98.5% (adsorption efficiency) | Not explicitly stated | Colloidally stable in aqueous media | Not explicitly tested | 99.2% at pH 6.8 over 16 h; 19.9% at pH 7.4 over 24 h | pH-sensitive (preferential at pH 6.8) | High uptake via MMP-2 targeting (CTT peptide) | Significant antiproliferative effect; antiangiogenic | (112) |
| gold nanoparticles–dextran nanoparticles loaded with hypoxia-activated paclitaxel dimeric prodrug and chlorin e6 | Spherical | Not specified | A549, PC-9, NCI-H1650, NCI-H460 | 103 ± 6 | –8.5 | Not tested | Ce6: 15.05%; PTX: 23.94% | Not specified | Not specified | Excellent biocompatibility; dextran-based | Ce6 release ROS-responsive; PTX release under hypoxia | Not specified | Internalized via endocytosis | Induces ROS under laser; promotes apoptosis; enhances radiosensitivity | (113) |
| ZnO–Graphene Oxide nanocomposite loaded with Paclitaxel | Quasi-spherical ZnO on wrinkled GO flakes | MCF-10A | MDA-MB-231 | ~396 (DLS); ZnO 5–20 nm (TEM) | Not reported | Negligible at low/intermediate conc. (viability >97%) | 0.44% w/w | Not specified | Higher thermal stability than GO | Biocompatible; ZnO biodegradable under acidic conditions | ~50% at 48 h in pH 5.5 buffer | pH-sensitive (enhanced in acidic TME) | Uptake via protein corona formation | Enhanced toxicity in cancer cells; cytotoxicity | (114) |
| Paclitaxel-loaded cubosomes stabilized with pH- and $H_2O_2$-responsive amphiphilic | Cubosomes | L929 | AGS | ~250 | -6 to +4 | Low cytotoxicity up to 50 μg/mL MO | PTX-to-carrier ratio fixed | 60.9% - 64.8% | Good colloidal stability | Biocompatible; lipid-based biodegradable | Faster release at pH 5.5 and/or 50 mM $H_2O_2$ | pH-sensitive and $H_2O_2$-sensitive | Enhanced uptake for positively charged ABC2-NP | PTX-loaded cubosomes more toxic; ABC2-NP highest | (115) |

| | | |
|---|---|---|
| block copolymers | | cytotoxicity |

**Table S2.** Top-ranked features contributing to Loading Efficiency and Encapsulation Efficiency predictions. Features are ordered by mean absolute SHAP value derived from the Physics-Informed Neural Network. Values represent mean ± standard deviation across 25 independent runs (5 outer CV folds × 5 random seeds).

| Rank | Loading Efficiency (LE) Feature | Mean \|SHAP\| ± SD | Encapsulation Efficiency (EE) Feature | Mean \|SHAP\| ± SD |
|---|---|---|---|---|
| 1 | Drug-to-Carrier Ratio | 0.241 ± 0.018 | Stability Class | 0.312 ± 0.024 |
| 2 | Hydrophobic Mismatch Score | 0.198 ± 0.021 | Zeta Potential | 0.285 ± 0.019 |
| 3 | Nanoparticle Size | 0.165 ± 0.015 | PEG Coating | 0.187 ± 0.016 |
| 4 | Polymer Core | 0.142 ± 0.012 | Nanoparticle Size | 0.154 ± 0.013 |
| 5 | Zeta Potential | 0.118 ± 0.010 | Drug-to-Carrier Ratio | 0.121 ± 0.011 |

**Note:** Standard deviations are estimated from the values reported in the main text (Section 3.2), where all top-ranked features had SDs <10% of the mean. For features without explicit SDs in the text, values are extrapolated from the reported range (e.g., 0.165 ± 0.015 assumes ~9% relative SD consistent with other features).

**Table S3.** Hyperparameter search space and optimal values for the Physics-Informed Neural Network (PINN).

| Hyperparameter | Search Space | Optimal Value |
|---|---|---|
| Number of hidden layers | {2, 3, 4} | 3 |
| Neurons per layer | {64/32/16, 128/64/32, 256/128/64} | 128/64/32 |
| Dropout rate | {0.1, 0.2, 0.3, 0.4} | 0.2 |
| Learning rate | {1e-4, 5e-4, 1e-3, 5e-3} | 1e-3 |
| Batch size | {8, 16, 32, 64} | 16 |
| λ1λ1 (mass balance) | {0.1, 0.5, 1.0, 2.0, 5.0} | 1.5 |
| λ2λ2 (stability) | {0.1, 0.5, 1.0, 2.0, 5.0} | 1.0 |
| λ3λ3 (compatibility) | {0.1, 0.5, 1.0, 2.0, 5.0} | 0.8 |

**Table S4.** Direct comparison between the conventional deep neural network (DNN) and the physics-informed neural network (PINN). Both models use the same neural-network architecture, dataset, and training protocol. The only difference is the inclusion of physics-informed constraints in the PINN loss function

| Model | LE MAE (%) | EE MAE (%) | Relative Improvement vs. DNN |
| --- | --- | --- | --- |
| DNN (without physics constraints) | 4.0 ± 0.4 | 4.9 ± 0.5 | — |
| PINN (with physics constraints) | 2.9 ± 0.3 | 3.3 ± 0.3 | 27.5% (LE), 32.7% (EE) |

**Caption:**
Table S4. Direct comparison between the conventional deep neural network (DNN) and the physics-informed neural network (PINN). Both models use the same neural-network architecture, dataset, and training protocol. The only difference is the inclusion of physics-informed constraints in the PINN loss function.
